# Psilocybin reshapes the brain’s dynamical landscape across functional networks and task contexts

**DOI:** 10.64898/2026.12.23.776408

**Authors:** Gianpaolo Del Mauro, Ze Wang

## Abstract

The prevailing entropic brain hypothesis proposes that psychedelics make brain activity more disordered while a global change of disorder under psychedelics has been extensively studied, the specific forms of disorder remain understudied. The brain could either visit a broader repertoire of activity configurations, or it could move more often among configurations it already visits. These two disorder forms have different implications for how psychedelics reshape the time course of brain activity, yet summary entropy and connectivity measures do not distinguish them. We here separated them using pairwise maximum entropy models (MEM) and energy landscape analysis (ELA) of cortical fMRI from the PsiConnect study, in which healthy adults were scanned at baseline and after 19 mg of psilocybin during rest, guided meditation, music listening, and movie watching. Because ELA follows the order in which activity configurations occur, it separates switching between energy basins from the breadth of the states visited. Bayesian hierarchical models tested whether effects generalized across contexts. The most consistent effect of psilocybin was faster switching: pooled basin transition rates increased within all seven cortical networks and in a model of the seven network-average signals. Repertoire expansion was more selective and was credible mainly within the visual and default mode networks. Whole-cortex Ising temperature increased by about 5 to 8% and in most of brain networks independently of the task context. Sensitivity analyses performed on a small sample of seven participants showed convergent results. These results suggest that the increase in brain entropy under psilocybin is expressed mainly as a change in the temporal organization of cortical activity, with broader exploration of states confined to specific networks. Cross-sample entropy also increased widely and correlated with Ising temperature and ELA metrics, suggesting that a more disordered brain state is associated with reduced pattern similarity between brain regions.

## Introduction

Psychedelics such as psilocybin produce profound changes in conscious experience [1], [2] and show therapeutic promise [3], [4]. Acting primarily at serotonin 5-HT2A receptors, they promote neural plasticity [5], [6], [7], [8] and reshape large-scale cortical dynamics [9], [10]. An influential account of these effects, the entropic brain hypothesis, proposes that psychedelics increase the disorder, or entropy, of spontaneous brain activity[11], [12], and desynchronization and increased entropy have been reported across imaging modalities and computational models [13], [14], [15]. Entropy, however, summarizes disorder in a global manner without specifying its subtypes. Activity can become more disordered because it reaches configurations that are rarely visited in the ordinary state, or because it moves more freely among the same configurations. The first is an expansion of the state repertoire; the second is a change in its temporal organization. A broader repertoire implies access to new brain states, whereas faster switching implies weaker persistence of the states the brain already occupies. These differences cannot be differentiated with a single entropy estimate.

Here we asked whether acute psilocybin effects broaden the repertoire of cortical activity patterns, increases the rate at which the brain moving among them or both. These possibilities make different predictions. A scan can contain more transitions between recurring patterns while visiting much the same set of configurations. Distinguishing these effects helps specify what greater dynamical disorder means for the time course of brain activity.

Answering this question requires investigating the configurations the cortex can occupy and of the order in which they occur. Pairwise maximum entropy models (MEMs) provide a statistical framework for characterizing cortical configurations [16], [17]. Functional MRI studies have shown that psychedelics reorganize cortical functional connectivity, including changes in network segregation and in the balance between unimodal and transmodal connectivity [2], [18], [19], [20], [21], [22], [23].

Dynamic connectivity studies have also reported changes in the repertoire and variability of connectivity patterns [24], [25]. These approaches, however, summarize connectivity over a whole scan or over sliding windows whose length is chosen in advance, which fixes the time scale of the analysis and does not describe the full set of configurations the cortex can occupy. Those observations therefore motivate a test at the level of successive activity configurations, sampled at every time point. By binarizing each region’s signal at each time point into active and inactive, MEMs find the least structured probability distribution over all possible activity configurations that still reproduces each region’s mean activation and each pair’s coactivation. This distribution can be written as an energy, so that frequently observed configurations lie at low energy. The framework suits the present question for two reasons: it operates at the resolution of single volumes rather than sliding windows, and a model fitted to all scans together provides a common reference against which baseline and psilocybin sessions can be compared. Importantly, two derivatives of the MEM can be used to address the aforementioned two forms of disorder. Ising temperature, which is higher under LSD[26], rescales the reference model to fit each scan. A higher fitted temperature flattens the model’s probability distribution, so that more configurations become comparably likely. Temperature therefore indexes disorder in which configurations are occupied, but the fit does not use the temporal ordering of the observations and cannot detect a change in switching. Energy landscape analysis (ELA) adds this temporal dimension[16], [27]. It assigns each observed configuration to a basin around a local minimum of the fitted energy and follows the sequence of basins over the scan. We used basin transition rate to measure switching, the number of distinct observed configurations to measure repertoire breadth over a scan, and average energy trace to describe which parts of the fitted landscape were occupied[27]. To the best of our knowledge, ELA has not been applied to the psychedelic state research. We fitted landscapes at two spatial scales. A between-network model, with the seven canonical network-average signals as nodes, asks whether the large-scale system switches more often. Within-network models, with the regions of each network as nodes, ask whether any change is general across cortex or concentrated in particular networks.

The PsiConnect protocol [23], [28] scanned human subjects in four contexts, which allowed us to ask whether these changes are a stable property of the psilocybin state. Psilocybin-related changes in functional connectivity depend on the scanning context [28], so we used Bayesian hierarchical models that estimate a separate effect in each context while partially pooling these effects toward a population-level estimate. This yields a graded measure of how consistently each change generalizes, instead of four separate significance tests. We also complemented the MEM analyses with cross-sample entropy (CrEn), a model-free measure of the irregularity of the joint dynamics of two regions: higher values mean that similar BOLD patterns in the two regions less often remain similar when extended by one time point [29], [30]. Since CrEn does not binarize the signal, agreement between CrEn and ELA would indicate that the faster basin switching seen with the MEM does not simply arise from the binarization step. Previous reports that fMRI entropy estimates depend on the metric and time scale motivated examining the sensitivity of CrEn to temporal filtering [31]

Using paired PsiConnect scans acquired at baseline and after 19 mg of psilocybin [28], we tested whether acute psilocybin was associated with a less constrained exploration of cortical activity configurations across rest, guided meditation, music listening, and movie watching, and whether any such change was consistent across these contexts. This hypothesis predicts higher basin transition rates and more distinct observed configurations, both within individual cortical networks and across the system of seven network-average signals. We also examined whether Ising temperature and CrEn increased, whether changes in these measures tracked changes in ELA metrics across participants, and whether the imaging measures were associated with ego dissolution during scanning

## Materials and methods

### Participants

Sixty-five healthy adults 18–55 years of age (37.7 ± 10.7; 30 female and 35 male) with no psychedelic experience were originally recruited by PsiConnect [23], [28]. The design includes resting-state scans and three naturalistic conditions, guided meditation, music listening, and movie watching, for a total of three eyes-closed and one eyes-opened conditions. After excluding participants who met exclusion criteria or with missing data^35^, and two additional scans (one rest and one music) due to short time length, the final analyzed fMRI sample consisted of rest = 59, meditation = 58, music = 55 and movie = 57.

### Functional MRI acquisition

Blood-oxygenation-level-dependent (BOLD) fMRI data was collected using a multi-echo, multi-band, echo-planar imaging, T2*-weighted sequence. The acquisition parameters were: TR of 910 ms, multi-echo TE of 12.60 ms, 29.23 ms, 45.86 ms, 62.49 ms, multi-band acceleration factor of 4, field of view of 206 mm, RL phase encoding direction, and 3.2 mm isotropic voxels. The scan durations were: resting state with eyes closed (8 minutes, 505 volumes), audio-guided meditation with eyes closed (6:30 minutes, 405 volumes), music listening with eyes closed (11:24 minutes, 728 volumes), movie watching (6:00 minutes, 372 volumes).

### fMRI preprocessing and denoising

Preprocessing is fully described in [23]. Data were preprocessed with fMRIPrep [32], [33] 22.0.2 and cleaned via regression in SPM12 using a general linear model. Cleaned volumetric data were projected to the FreeSurfer left-right-symmetric cortical surface template with 32000 vertices for each hemisphere (fsLR32k) and finally parcellated in 300 cortical regions of the Schaefer atlas [34], whose labels also provide each region’s membership to one of the seven Yeo resting-state networks: Visual (VIS), Somatomotor (SMN), Dorsal Attention (DAN), Ventral Attention/Salience (VAN), Limbic (LIM), Fronto-parietal Control (FPN), and Default Mode (DMN) networks [35].

### Ising temperature estimation

Ising temperature was estimated following the approach proposed by [**26**] to characterize changes in the statistical organization of brain activity under psychedelics. For each task and each region set (whole-brain, and separately for each of the seven Yeo resting-state networks), MEM parameters were first fit on the pooled, binarized activity of all paired subjects’ baseline and psilocybin scans together (see MEM analysis for the binarization procedure), defining a common reference ("archetype") Ising model at a nominal inverse temperature of β=1. With these reference parameters held fixed, an individual scalar inverse-temperature parameter was then estimated for each participant and session by finding the value of β whose mean-field-predicted mean activation and pairwise correlation structure best matched that scan’s own empirical statistics. Temperature was defined as the reciprocal of this fitted β, with higher temperatures indicating a less constrained, more disordered distribution of brain configurations relative to the reference model. Temperature was estimated separately for baseline and psilocybin sessions, then psilocybin-induced differences were assessed using the Wilcoxon signed-rank test, applied to paired within-subject Ising temperature estimates for the whole brain and each of the seven brain network models. For the networks specific models, because the comparison of interest was whether the psilocybin effect on temperature differed across networks, p-values were corrected using the Benjamini-Hochberg false discovery rate (FDR) procedure within each task separately, across its 7 network-level p-values. Whole brain Ising temperature across contexts was also estimated and compared between baseline and psilocybin sessions using the AAL90 atlas, consistently with [**26**].

### ELA

ELA, unlike the temperature fit, follows the sequence of configurations over time and can therefore separate switching from repertoire breadth. MEM and ELA implementation has been described previously in detail [16], [17]. Briefly, the pipeline identifies a parameter vector h, corresponding to node activation (first-order), and a parameter matrix J, corresponding to co-activation of node-pairs for binary network state data (second-order). Parameters (h, J) were estimated from binary state vectors concatenated across all subjects, sessions, and timepoints via a two-stage pseudo-likelihood/L-BFGS-B procedure. MEM was implemented independently for each of the four tasks (rest: 58,882; meditation: 46,334; music: 79,532; movie: 41,828 observations) (three participants, two in Meditation and one in Movie, had less time-points than the others, see Table S1), carrying out two separate analysis: (i) using resting-state networks as nodes (seven nodes) (between-networks ELA); (ii) analyzing each network independently, with brain regions as nodes (within-networks ELA). To generate the binary state vectors, each subject’s BOLD timeseries was z-scored per node and binarized at zero (active if z > 0, inactive if z ≤ 0) to generate a set of vectors with entries 1 for active nodes and –1 for inactive. For (ii), models were restricted to 10 regions (nodes) to avoid the excessive computation required during MEM fitting for all 2^n^ configurations of n nodes. To avoid bias due to nodes selection, MEMs were run with permutation tests using 500 randomly selected 10-nodes sets for each network. Additionally, analyses were performed using brain regions that exhibited the ten most frequent (top-switching) or ten least frequent (bottom-switching) changes in binarized state (i.e., switches between 0 and 1, corresponding to activation levels crossing the binarization threshold) across tasks, as described in [27].

After fitting MEM parameters, the following metrics were calculated: (i) the number of distinct binary states per subject; (ii) subject-level mean energy trace, computed as the average of the instantaneous state energies across timepoints; (iii) basin transition rates, derived from successive basin assignments, with basins defined by monotonically decreasing energy paths from each state to its nearest local minimum. Differences between baseline and psilocybin sessions were assessed using the Wilcoxon signed-rank test, applied to paired within-subject observations for each of the three main metrics. For the fixed-nodes analysis, models were ran separately for the top-switching and bottom-switching nodes of each network. In order to control for the multiple comparisons arising from testing three metrics across both node-selection models within the same network, p-values were corrected using the FDR procedure, applied within each network separately for each task, pooling together the three metrics from both its top-switching and bottom-switching models (i.e., the correction family comprised six p-values—three metrics x two node-selection models—for a given task and network). Similarly, for between-networks ELA the FDR method was applied to correct from testing the three metrics for each task separately. As the number of visited states scales with run length, we performed sensitivity analyses by estimating and computing the number of states after truncating Rest, Meditation, and Music to Movie length.

MEM analyses were performed with elapy (https://github.com/okumakito/elapy), using modification described in [27]. Optimization details are described in Supplementary Materials and Tables S2-S3.

### Bayesian framework

Unlike traditional frequentist approaches aiming at categorical yes/no answers on effects, Bayesian framework allows for graded probabilistic inference. Moreover, it enables us to pool together results from four different task contexts by answering the question: ‘How sure are we that these networks’ psilocybin-related change is consistent across task contexts?’. We constructed a Bayesian hierarchical regression for each between- and within-networks analysis. Task-specific effects were partially pooled toward a population-level estimate within each hierarchical model, allowing each task to have its own effect size while testing whether that effect generalizes across contexts. Full posterior distributions were derived for each psilocybin’s estimated effects on the number of distinct binary states, mean energy trace, and basin transition rates pooled across the four tasks. For within-networks analysis, subject-level values were obtained by averaging the results of the 500 permutation tests. For within networks models, the average number of states was truncated to integer before fitting the models.

Importantly, Bayesian hierarchical regression does not require correction for multiple comparisons when models are independently specified, enabling us to estimate a separate Bayesian model per MEM feature.

### Bayesian models specification

For each metric, task-specific psilocybin effects were estimated using a hierarchical model with subject-level random intercepts. Models were fitted using PyMC 5.6.1 [36], posterior summaries and convergence diagnostics were computed with ArviZ 0.15.1 [37].

### Priors — continuous metrics (transition rate and mean energy)

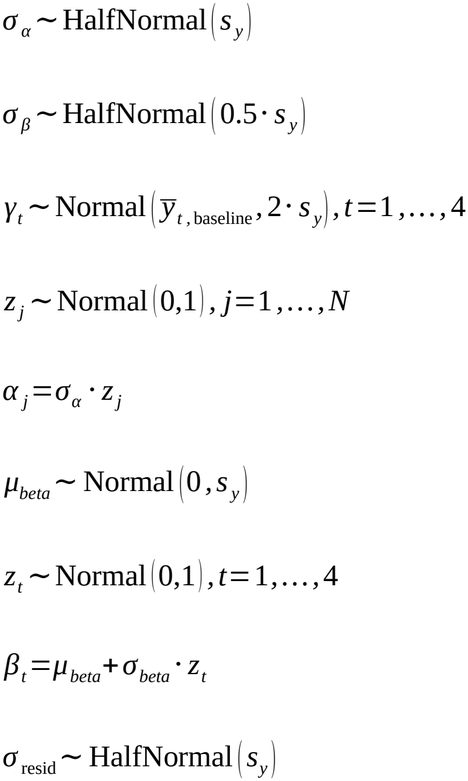

### Priors — count metric (number of distinct states)

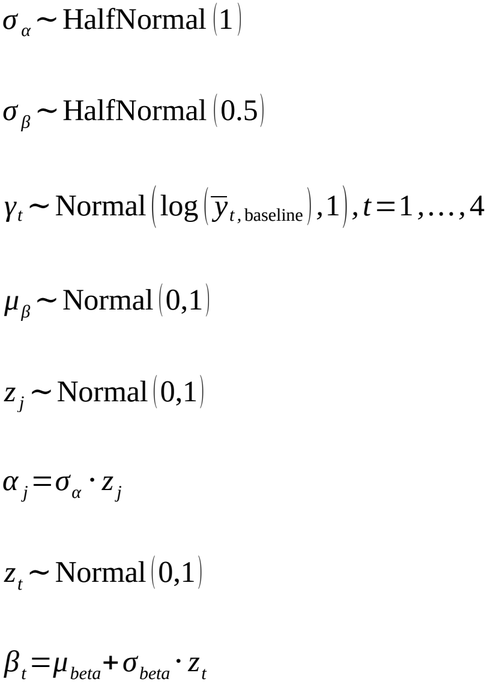

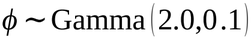

### Likelihood — continuous metrics (transition rate and mean energy)

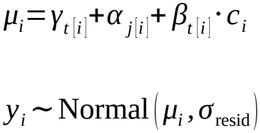

### Likelihood — count metric (number of distinct states)

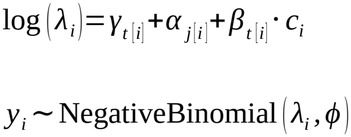

Here,*γ_t_* denotes the task-specific intercept for task *t* , accounting for differences in baseline rates or levels across the four task contexts; *α_j_*denotes the subject-level random intercept for participant *j*, capturing stable between-subject differences independent of task or condition; and *β_t_*denotes the task-specific psilocybin effect. Task-specific effects were modeled hierarchically through *μ_β_*and *σ_β_*, where *μ_β_*represents the population-level psilocybin effect pooled across task contexts and *σ_β_* represents between-task variability in this effect. The latent variables *z_j_* and *z_t_*follow standard Normal distributions and provide the non-centered parameterization of the subject- and task-level effects, respectively. For observation *i*, *t* [ *i* ]and *j* [ *i* ]identify the corresponding task and participant, *c_i_* was coded 0 for baseline and 1 for psilocybin, and *y_i_*denotes the corresponding MEM-derived summary metric.

For continuous metrics, *s_y_* denotes the standard deviation of *y_i_* across baseline-session observations within each model. This baseline SD was used to set the prior scales for subject-level variability (*σ_α_*), the population-level psilocybin effect (*μ_β_*), residual variability (*σ*_resid_), and between-task variability (*σ_β_*, with scale 0.5 ⋅ *s_y_* ). Task-specific intercept priors (*γ_t_* ) were centered on the corresponding baseline-session task means, *ȳ*_t,baseline_, with standard deviation 2 ⋅ *s_y_*. Thus, continuous metrics used empirically scaled weakly informative priors based exclusively on baseline observations and independent of the psilocybin observations.

For the count-valued number of distinct states, fixed prior scales of 1.0, 0.5, and 1.0 were used for *σ_α_*, *σ_β_*, and *μ_β_*respectively, on the log scale, while *γ_t_* was centered on the log baseline-session task mean, log (*ȳ*_*t*, baseline_), with standard deviation 1.0. The Negative Binomial dispersion parameter *ϕ* followed a Gamma (2.0,0 .1) prior. Subject- and task-level random effects were implemented using non-centered parameterizations to improve sampling efficiency and posterior geometry.

The joint posterior distribution of model parameters was approximated using Markov chain Monte Carlo (MCMC) sampling implemented. Four chains were run, each with 4,000 tuning iterations followed by 2,000 posterior draws, yielding 8,000 post-tuning draws in total. The target acceptance rate was set to 0.99. Distinct per-chain random seeds were derived from a fixed master seed, ensuring reproducibility while allowing convergence to be assessed through agreement among independently initialized chains. Sampling convergence and efficiency were evaluated using the rank-normalized potential scale reduction factor (*R̂*), bulk and tail effective sample sizes (bulk-ESS, tail-ESS), and the number of divergent transitions. Convergence was considered satisfactory when *R̂* ≤ 1.01 and both bulk- and tail-ESS exceeded 400 for all parameters[38]; all main models met these criteria (maximum *R̂* = 1.00; minimum bulk-ESS = 1,501; minimum tail-ESS = 1,544). Divergences were observed in 10 of 24 models (at most 14 of 8,000 draws, 0.18%), predominantly in the count models. Model adequacy was assessed with posterior predictive checks for all models: for each task we compared observed and replicated data on the mean and SD of each session and of the within-subject change (psilocybin − baseline), summarized as posterior predictive p-values. For each population-level effect (*μ_β_*), we computed the posterior mean, the 95% highest density interval (HDI), and the probability of direction, pd = max{P(*μ_β_* > 0 | y), P(*μ_β_*< 0 | y)}. Effects were considered credible when their 95% HDI excluded zero; pd conveys the strength of posterior evidence beyond this binary decision. Consistency of the psilocybin effect across tasks was summarized by the joint posterior probability that all four task-specific effects β_t_ had the same sign (the proportion of posterior draws in which all four were > 0, or all < 0). To test network-specific inferences directly, we fitted, for each metric, a single hierarchical model including all seven networks. The structure of the main models was retained (task-specific intercepts, subject-level random intercepts, task-specific psilocybin effects partially pooled within each network), with an additional level in which network-level psilocybin effects were partially pooled toward a global effect. Subject intercept variances, between-task variances and residual variances (negative binomial dispersions for distinct states) were network-specific. To place networks on a common scale, transition rate and energy mean were divided by each network’s pooled within-task baseline SD, so that effects are expressed in baseline-SD units; distinct states were modeled on the log scale (effects = log ratios). Priors otherwise matched the main models with s_y_ = 1. Network differences were assessed with posterior contrasts μ_β,a_ − μ_β,b_ for all 21 network pairs, summarized by their posterior mean, 95% HDI and pd. Sampling settings and convergence criteria were as for the main models.

### Cross-regional SampEn

Because the MEM requires each regional signal to be binarized (active vs. inactive), small fluctuations around the threshold could in principle inflate the number of state changes. We therefore also computed cross-sample entropy (CrEn) [29], [30], a model-free measure of how irregular the joint dynamics of two regions are, obtained directly from the continuous BOLD signals. If CrEn also indicated less persistent dynamics under psilocybin, the faster basin switching would be unlikely to arise from the binarization step alone. CrEn was estimated for each pair of regions, and eventually averaged within each network. For each time series, a sliding window with a length *m* is used to extract the time segments. Each time segment of one time series is compared to all time segments from the other time series. A match is identified if the distance between the two compared time segments is smaller than or equal to a predefined threshold *r*. In this paper, the distance used is the Chebychev distance and the threshold *r* was calculated for each individual ROI pair as

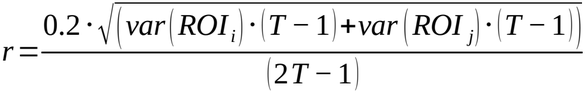

After comparing all time segments of each time series, the total number of matches are countered as

*B^m^* (*r* ). The next step is to extend m by 1 and repeat the segment extraction, matching and counting process to get the total number of matches *B^m^*^+1^(*r* ). Cross-regional SampEn is finally calculated as:

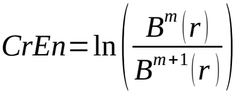

Within- and between-networks differences in CrEn induced by psilocybin were assessed using the Wilcoxon signed-rank test for each network pair. To test the effect of the retained frequency, group differences were tested after applying a standard (0.008-0.09 Hz) and a narrow band filter (0.03–0.07 Hz) to fMRI data before computing CrEn[31]. P-values were corrected with the FDR procedure separately for each task.

Using Spearman correlation, psylocybin-baseline differences in CrEn within each network were correlated with i) the psylocybin-baseline difference of the Ising temperature in the corresponding network; ii) the psylocybin-baseline differences in number of distinct states, transition rate, and mean energy trace in the corresponding network (averaged across the 500 permutations for each participant). To relate CrEn to the between-network MEM model, which is fit as a single seven-node system and therefore yields whole-system metrics, the 7×7 matrix of network-pair CrEn was collapsed to a single value per participant and session. Specifically, the 21 off-diagonal (between-network) entries were averaged, excluding the within-network diagonal. The psilocybin-baseline difference of this whole-brain between-network CrEn was then correlated with the psilocybin-baseline differences in number of distinct states, transition rate, and mean energy trace of the between-network MEM model. For both correlation analysis, p-values were corrected independently for each task using the FDR method.

### Behavioral correlations

To test whether psilocybin-induced changes in brain dynamics tracked the acute subjective experience, we fitted linear mixed models pooling the four tasks (Rest, Meditation, Music, and Movie). The primary outcome was the change in Ising temperature (psilocybin − baseline), computed for the whole cortex and for each of the seven networks. Ego dissolution was measured with the Ego Dissolution Inventory (EDI; 0–100) [39], administered immediately after the MRI session (EDI 1) (50 participants with available scores, 193 scans). We focused on this measure because it was the only acute questionnaire that was both completed immediately after the scans and explicitly referred to the experience "while in the scanner". It is therefore the measure most closely matched in time and content to the imaging data. The Mystical Experience Questionnaire – Revised (MEQ30) [40], [41] and the 5-Dimension Altered States of Consciousness (5D-ASC) scale [42], [43]were completed at the end of the session (that included EEG recordings) and referred to the experience as a whole, both therefore capturing the post-fMRI part of the session. Together with MEQ30 and 5D-ASC, another EDI (EDI 2) questionnaire was administered at the end of the session. For the same reasons, the following analyses focused on EDI 1. Each model included EDI 1, task (sum-coded, so that the EDI coefficient is the slope averaged across tasks) and their interaction as fixed effects, and a random intercept per participant.

Models were estimated by maximum likelihood, and slopes are reported as the change in the outcome per EDI point. Differences in the EDI slope across conditions were assessed with a likelihood-ratio test of the EDI × task interaction. The whole-brain effect was tested first, and network effects were then corrected with FDR method across the seven networks. To assess whether the association depended on when ego dissolution was rated, we repeated the analysis with the second EDI 2 administration, completed at the end of the session. The same models, with the primary EDI 1 score, were applied to the other measures of brain dynamics. These were CrEn and three energy-landscape metrics from the maximum entropy models: number of distinct states, transition rate and mean energy. For CrEn, the whole-brain value (mean over all cortical ROI pairs) was tested first, followed by within-network values corrected across the seven networks. Energy-landscape metrics were derived from 10-ROI network models averaged over 500 random ROI subsets and corrected across the seven networks for each metric. The between-network model (built from the seven network-average signals) was reported separately, as it is not a whole-brain counterpart of the network models.

### Sensitivity analyses

The analyses described above, specifically Ising temperature, ELA, and CrEn, were replicated in a small sample of seven participants from the Psilocybin Precision Functional Mapping (PPFM) [13]. Briefly, participants underwent resting-state fMRI 60-180 minutes after administration of 25 mg psilocybin, preceded by a baseline acquisition. Preprocessing (see Supplementary Materials for detailed information), MEM, and CrEn estimation and analyses replicated the procedures described for the main sample. One participant was excluded from the analyses as reported in the original experiment. As the number of available imaging runs differed between participants, a maximum of two runs per condition were used for each participant. MEMs were estimated on the whole sample concatenating each participant’s four runs.

## Results

### Ising temperature

Whole-brain temperature was significantly higher (p < 0.05) for Rest (% increase = 5.8%), Meditation (4.8%), and Music (8.2%), but not for Movie (1.3%) (Figure S1). Results were consistent using the AAL90 atlas, with Movie showing a marginally significant increase (p = 0.04) (% increase: Rest 5.4%; Meditation 5.8%; Music 8.0%; Movie 2.6%). Network-specific Ising temperature showed significant increase in all task contexts. VIS expressed the highest temperature increase across all tasks, followed by DMN, DAN, and FPN. VAN showed significant temperature increase in Rest, Meditation, and Music, but not Movie. SMN displayed significant temperature increase in Music, and decrease in Movie. LIM showed no significant change (Figure 1). Overall, the Music and Movie tasks displayed, respectively, the strongest and weakest effects.

**Figure 1.**
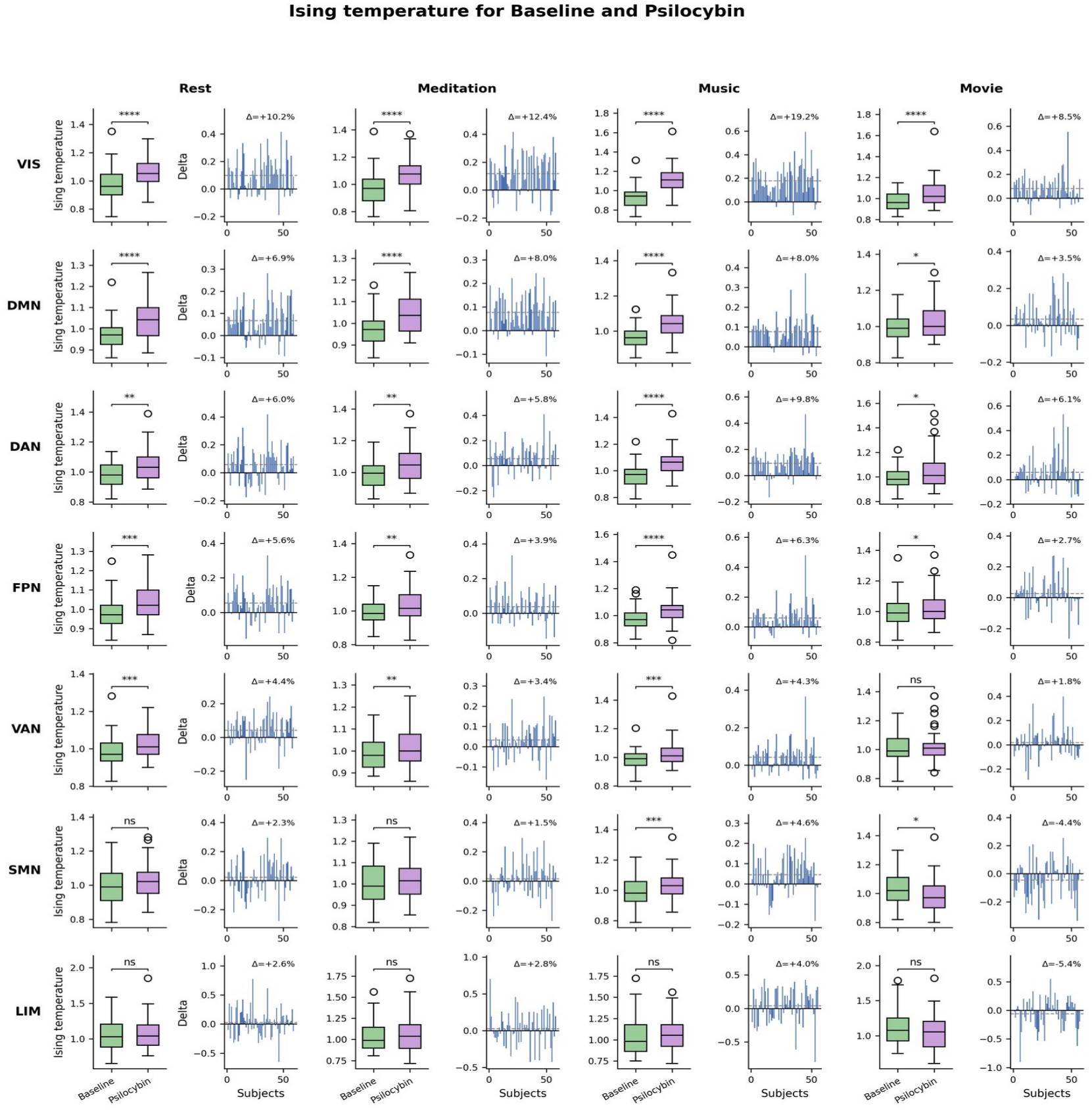
(Left) Ising temperature distribution in Baseline and Psilocybin conditions, for each network and task; (Right) Psilocybin – Baseline Ising temperature difference in each subject; Average group difference is reported on top of each plot. VIS = Visual Network; DMN = Default Mode Network; DAN = Dorsal Attention Network; FPN = Frontoparietal Network; VAN = Ventral Attention Network; SMN = Somatomotor Network; LIM = Limbic network. * = p-FDR < 0.05; ** = p-FDR < 0.01; *** = p-FDR < 0.001; **** = p-FDR < 0.0001; ns = non significant.

### ELA analysis

#### Between-networks ELA

The transition rate was higher significantly in the psilocybin session in two tasks, Rest and Movie. The mean energy was significantly lower in the psilocybin session in three tasks (non-significant in Meditation) (Figure 2A). To test whether the psilocybin-related change in whole-brain Ising temperature tracked changes in the between-network energy-landscape dynamics, we correlated, across subjects, the psilocybin minus baseline difference in whole-brain Ising temperature with the corresponding difference in the three metrics of the between-network MEM, using Spearman correlations computed separately for each task and FDR correction within each task. All correlations were positive. The number of distinct states (ρ = 0.30–0.51) and the transition rate (ρ = 0.39–0.55) correlated significantly with whole-brain temperature in every task. In contrast, the association with mean energy was weaker and reached significance only during rest (ρ = 0.28, p-FDR = 0.031; ρ = 0.12–0.21 in the other tasks, not significant) (Figure S2). Truncation reduced the absolute number of distinct states, as expected from fewer frames. It did not change the psilocybin effect, which was not significant in any task either at full length or at 367 frames (Fig. S3A, Table S4A).

**Figure 2.**
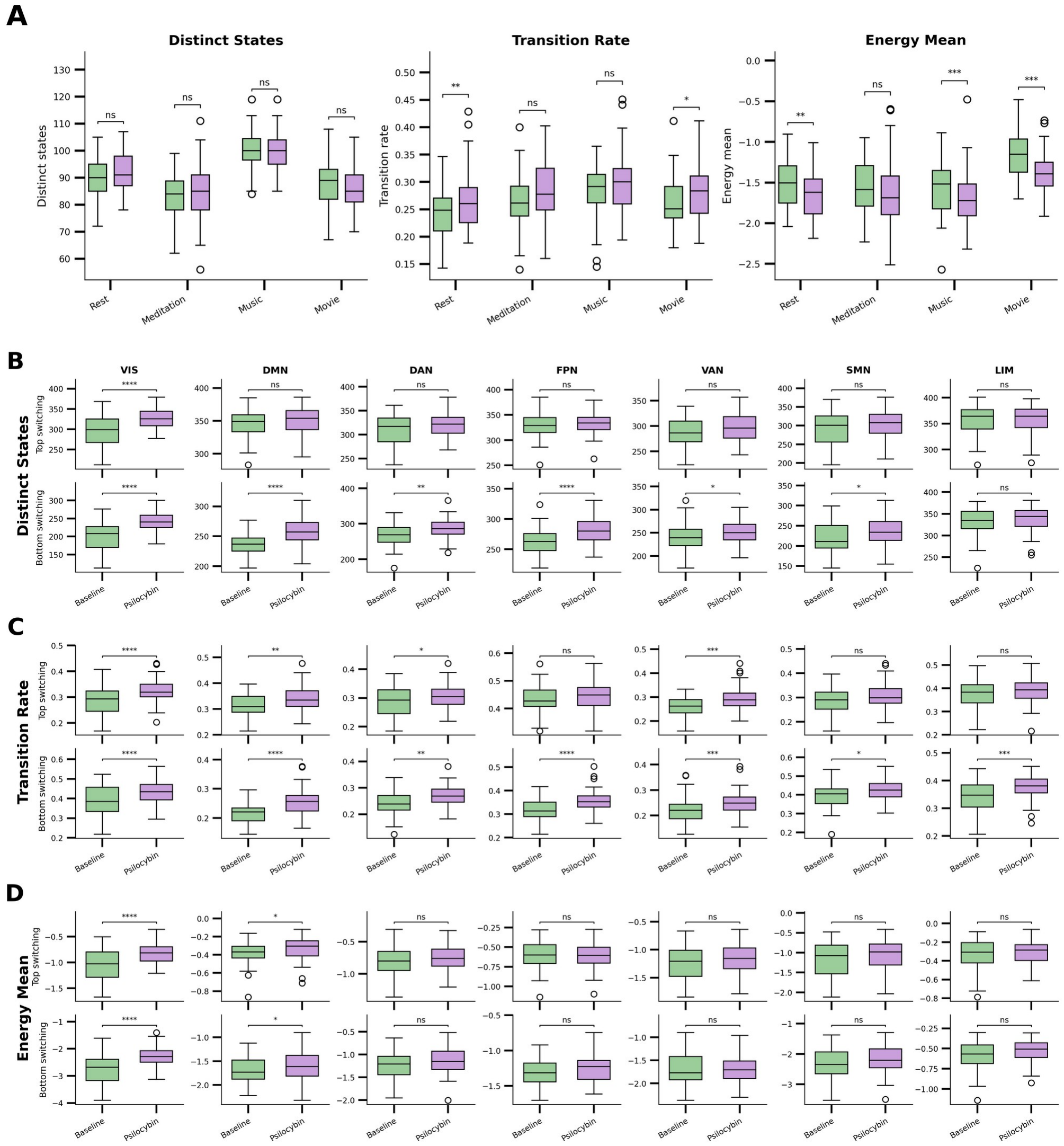
(A) Between-networks ELA. Distribution of the ELA-derived metrics in Baseline and Psilocybin conditions in each task. (B-D) Within-networks ELA. Distribution of the ELA-derived metrics in Baseline and Psilocybin conditions in each network in the Rest task. VIS = Visual Network; DMN = Default Mode Network; DAN = Dorsal Attention Network; FPN = Frontoparietal Network; VAN = Ventral Attention Network; SMN = Somatomotor Network; LIM = Limbic network. * = p-FDR < 0.05; ** = p-FDR < 0.01; *** = p-FDR < 0.001; **** = p-FDR < 0.0001; ns = non significant.

#### Within-networks ELA

Across all four tasks, networks, and both top/bottom switch-rate groups, every statistically significant paired Baseline-vs-Psilocybin difference (p-FDR<0.05) was an increase under psilocybin, and transition rate was the most consistently affected metric. Significant increase of the number of distinct states was driven almost entirely by the bottom-switching nodes. After matching the task length, effect sizes were nearly unchanged and mot of the effects remained significant, including all effects in VIS, DMN and DAN (Fig. S3B, Table S4B). The permutation analysis (see below) gave the same pattern (Figs. S4–S5, Table S4C).

The mean energy was the least sensitive metric. The VIS showed the most consistent effect across both switch groups and all three metrics, followed by the DMN. The LIM was the least responsive overall. Bottom-switching nodes (ROIs with the lowest baseline switch rate in each network) showed significantly more psilocybin-related increases than top-switching nodes across all three metrics. Results for the Rest task are showed in Figure 2 B-D. Results for the other tasks are reported in Figures S6-S8.

Permutation tests showed again transition rate as the strongest effect across tasks (percentage of significant comparisons > 90% in all task-network combinations, except three). VIS (percentage of significant comparisons > 89% in all three metrics) showed the most consistent effects across metrics, followed by the DMN and other higher-order networks, while SMN and LIM displayed the weakest affects. Overall, weakest effects were observed in the Movie task (Figure 3). Histograms with percentage of significant draws are displayed in Figures S9-S11.

**Figure 3:**
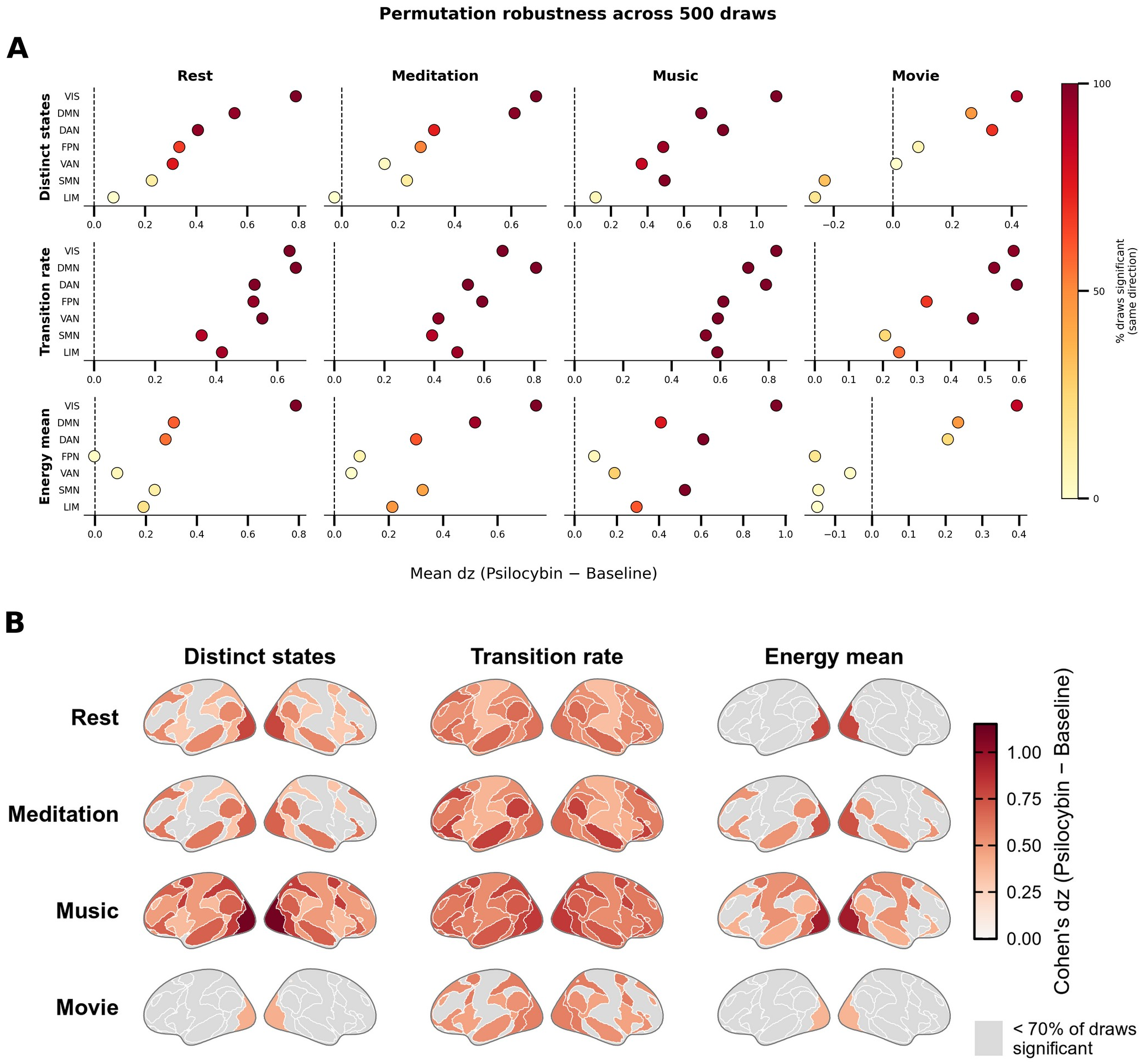
Permutation robustness across 500 draws, for each task and MEM-derived metric. x-axis: mean effect size across 500 draws; y-axis: network. Color-bar: percentage of significant draws (A). Average effect size across 500 draws. Networks with % of significant draws < 70% are showed in gray (B). Exact % of significant draws are showed in Figures S6-S8. VIS = Visual Network; DMN = Default Mode Network; DAN = Dorsal Attention Network; FPN = Frontoparietal Network; VAN = Ventral Attention Network; SMN = Somatomotor Network; LIM = Limbic network.

To test whether the psilocybin-induced change in Ising temperature tracked changes in the energy-landscape dynamics, we correlated, across subjects, the psilocybin minus baseline difference in each network’s personalized Ising temperature with the corresponding difference in the network’s ELA metrics (number of distinct states, transition rate and mean energy trace). Spearman correlations were computed separately for each task and network, with FDR correction applied within each task across its 21 tests. All 84 correlations were positive and significant after correction. The strongest associations were with the number of distinct states (ρ = 0.73–0.95) and mean energy (ρ = 0.59–0.93), while associations with transition rate were more moderate (ρ = 0.41–0.80) (Figure S12).

### Bayesian hierarchical regressions

For both between- and within-networks ELA, we derived full posterior distributions for each tasks’ estimated effects on number of distinct states, transition rate, and mean energy trace. Robust cross-tasks psilocybin effects are those that have distributions that are distant from zero, show lower dispersion and overlap/consistency in divergence from zero across tasks. The psilocybin effect on transition rate was positive in all four tasks with posterior probability ≥ 0.995 in every network and in the between-network model; for distinct states and energy mean this held in VIS, DMN and DAN (≥ 0.993), and between-network energy mean decreased in all four tasks (0.975). Bayesian posterior distributions for between-networks ELA analysis are showed in Figure 4A. Posterior inference revealed a consistent pattern of increased transition rate across tasks, with low dispersion and high overlapping of the distributions. Posterior inference also revealed reduced mean energy trace, although exhibiting higher dispersion and less overlapping across tasks. Forest plots of the population-average affects, with 95% HDI not crossing zero for both transition rates and mean energy, are displayed in Figure S10. 95% HDI and pd are reported in Table S5.

**Figure 4.**
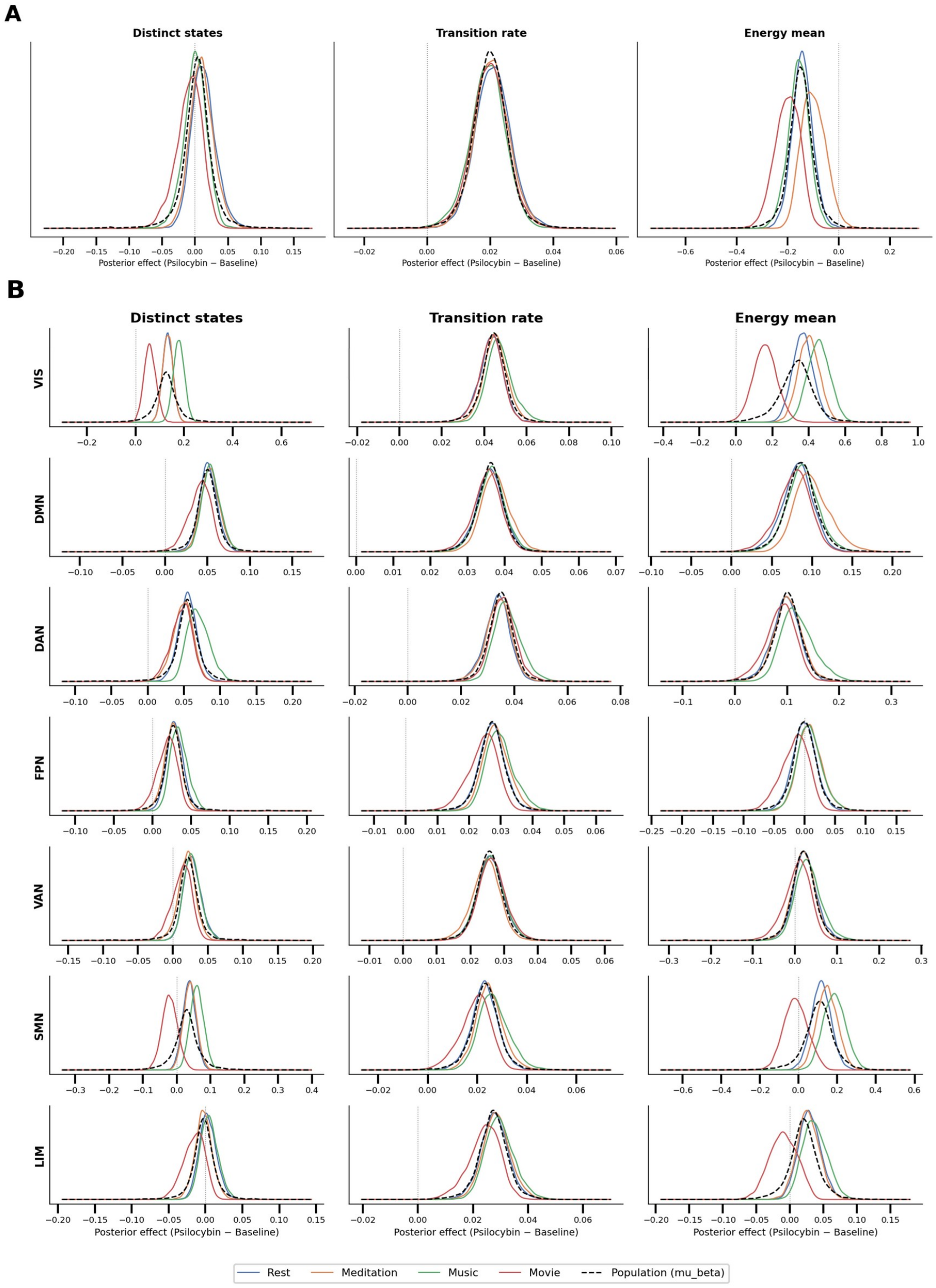
Posterior distribution plots from Bayesian modeling for the psilocybin effects in between-networks (A) and within-networks (B) ELA for each task. Posterior distributions provide estimates of both the uncertainty (distribution width) and magnitude (peak location on the x axis) of psilocybin effects for each task.

Bayesian posterior distributions for the within-networks MEM analysis are shown in Figure 4B (one row per network, one column per metric). As in the between-networks analysis, transition rate showed the most robust cross-task psilocybin effect: all seven networks’ posterior distributions were clearly displaced from zero (95% HDI excluding zero in every case), with low dispersion and high overlap across tasks, suggesting a consistent network-independent increase in transition rate. Posterior inference for number of distinct states was more heterogeneous: only DMN and DAN showed distributions robustly displaced from zero, whereas in VIS the 95% HDI narrowly included zero (lower bound −0.0007; pd = 0.978), indicating a likely but less certain increase. The remaining four networks (FPN, VAN, SMN, and LIM) showed distributions overlapping zero and/or poor cross-task consistency and were not considered robust. Matching the tasks’ length led to the same conclusions: the population effect remained credible in DMN and DAN, became credible in VIS, and remained non-credible in the other networks and the between-network model (Fig. S13, Table S4D). Mean energy trace showed a similar pattern, with only VIS (lower overlap across tasks), DMN, and DAN reaching credibility, all showing an increase in mean energy. Forest plots of the population-average effects with HDI are displayed in Figure S14. 95% HDI and pd are reported in Table S6. Credibility intervals exclude zero for transition rate in all seven networks, for distinct states in DMN and DAN, and for mean energy in VIS, DMN, and DAN.

Posterior predictive checks reproduced session means and within-subject changes (Table S7). A joint model across the seven networks reproduced the network-level pattern (Figure S15, Table S8). Transition rate increased credibly in all seven networks (global effect 0.81 baseline SD, 95% HDI [0.58, 1.03]), and energy mean in VIS, DMN and DAN (global effect 0.31 SD [0.06, 0.57]). For distinct states, effects were credible in DMN and DAN and additionally in FPN and VAN, whereas the VIS estimate shrank toward the global effect and was not credible (log ratio 0.056 [−0.002, 0.134]). No pairwise contrast between networks was credible for any metric (all 95% HDIs included zero) (Table S9). Thus, networks differed in whether a credible effect was detected, but the magnitudes of the effects could not be credibly distinguished between networks.

### Cross-regional SampEn

In each task and network, we observed a widespread increase of CrEn (Figure 5A). Applying different temporal bandpass filters affected the results (Figure S16): a standard filter (0.008-0.09 Hz) keeps the effect largely intact for Rest, Mediation, and Music, but turns the effects in the Movie task into negative and non-significant associations. Using a narrow band filter (0.03–0.07 Hz), only few positive effects in the Music task and VIS survive, and many non-significant associations become negative across the tasks.

**Figure 5.**
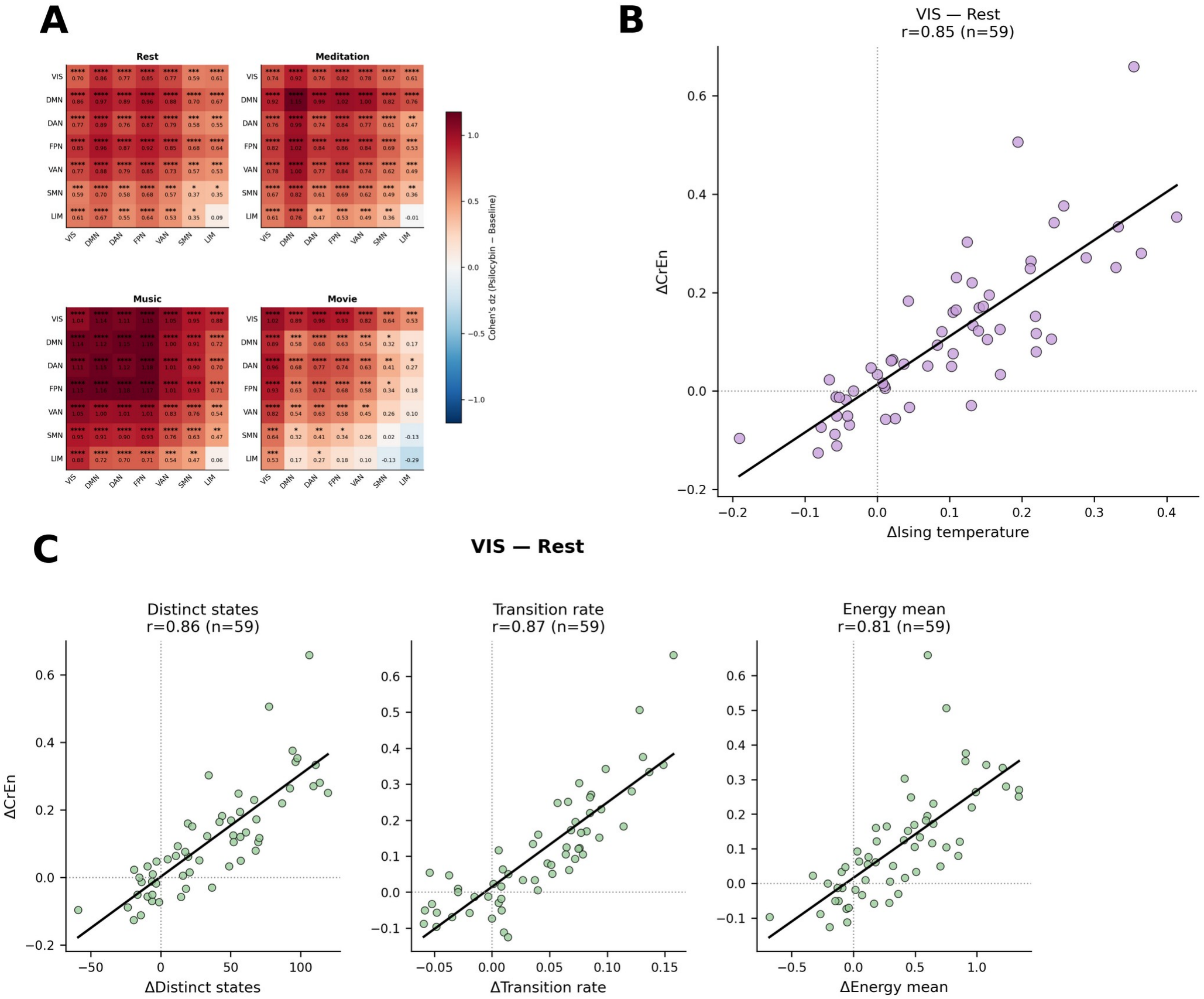
Psilocybin-Baseline different in CrEn in each task and network, with within-networks effects described by the matrices diagonals (A). Correlation between psilocybin-baseline change in CrEn and Ising temperature in VIS during Rest (B). Correlations between psilocybin-baseline change in CrEn and ELA metrics (change averaged across 500 permutations for each participant) in VIS during Rest (C).

The psilocybin-baseline changes within the resting-state networks were consistently correlated with networks’ specific Ising temperature (Figure 5B for VIS Rest, Figure S17 for the other networks and tasks) and with the same networks’ MEM dynamics metrics, particularly the change in transition rate and in the number of distinct visited states (Spearman’s r = 0.40–0.88; Figure 5C for VIS Rest, Figure S18 for the other networks and tasks), while the association with mean energy trace was comparatively weaker and occasionally non-significant. At the coarser, between-network scale this relationship was less consistent: only the change in transition rate remained robustly correlated with the global CrEn change across all four tasks (r = 0.56–0.71), the number of distinct states reached significance in three of four tasks (all but movie), and mean energy was never significantly associated with CrEn change (Figure S19).

### Behavioral correlations

Greater ego dissolution was associated with a larger psilocybin-induced increase in whole-brain Ising temperature (β = 6.7 × 10⁻⁴, p = 0.023). At the network level, the association was significant in VIS (β = 1.3 × 10⁻³, p-FDR = 0.018), VAN (β = 7.3 × 10⁻⁴, p-FDR = 0.018), SMN (β = 9.2 × 10⁻⁴, p-FDR = 0.018) and FPN (β = 7.5 × 10⁻⁴, p-FDR = 0.026). It was not significant in the DMN (p-FDR = 0.076), DAN (p-FDR = 0.076), and LIM (p-FDR = 0.59) (Figure 6). The EDI slope did not differ significantly across tasks (all interaction p ≥ 0.23). However, slopes were numerically largest at rest and smallest during the movie. EDI 2 was unrelated to the temperature change (p = 0.19), indicating that the association depended on when ego dissolution was rated. Related measures of brain dynamics showed associations in the same direction, but mostly non-significant: 27 of 28 network-level slopes across CrEn and the energy-landscape metrics were positive. Whole-brain CrEn did not reach significance (p = 0.081). Among the energy-landscape metrics, mean energy was associated with EDI in VIS (β = 4.0 × 10⁻³, p-FDR = 0.025), SMN (β = 3.4 × 10⁻³, p-FDR = 0.034) and DAN (β = 1.9 × 10⁻³, p-FDR = 0.048). The number of distinct states and the transition rate did not survive correction in any network (p-FDR ≥ 0.084). The only task-dependent effect was for transition rate in VIS (interaction p-FDR = 0.048): participants reporting greater ego dissolution showed a larger psilocybin-induced increase in VIS transition rate at rest (β = 9.6 × 10⁻⁴, p < 0.001), a weaker, non-significant increase during music (p = 0.069) and meditation (p = 0.23), and no association during the movie (p = 0.81). In the between-network model, EDI was associated with the number of distinct states (β = 0.057, p = 0.031) but not with transition rate or mean energy.

**Figure 6.**
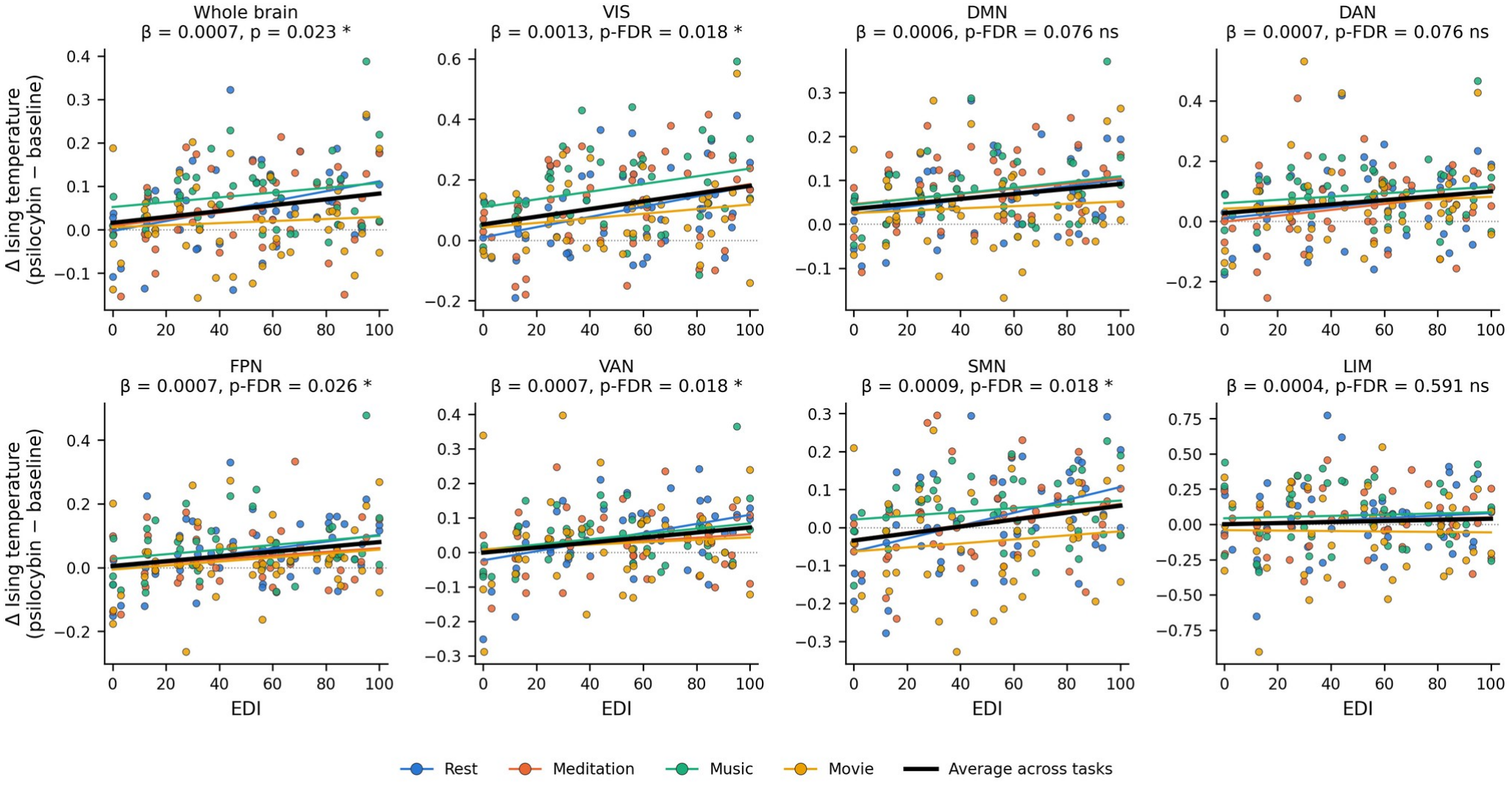
Association between EGO 1 scores and psilocybin-baseline change in whole-brain and within-networks Ising temperature. Black line indicates average affects across tasks, while colored lines indicate task-specific effects. * = p < 0.05; ns = non significant.

### Sensitivity analyses

With six participants, the smallest possible Wilcoxon signed-rank p-value is 0.031; results are therefore reported as effect sizes and directions, with Cohen’s dz corrected for small-sample bias (Hedges’ gz) and compared with the PsiConnect Rest task (Figure 7).

**Figure 7.**
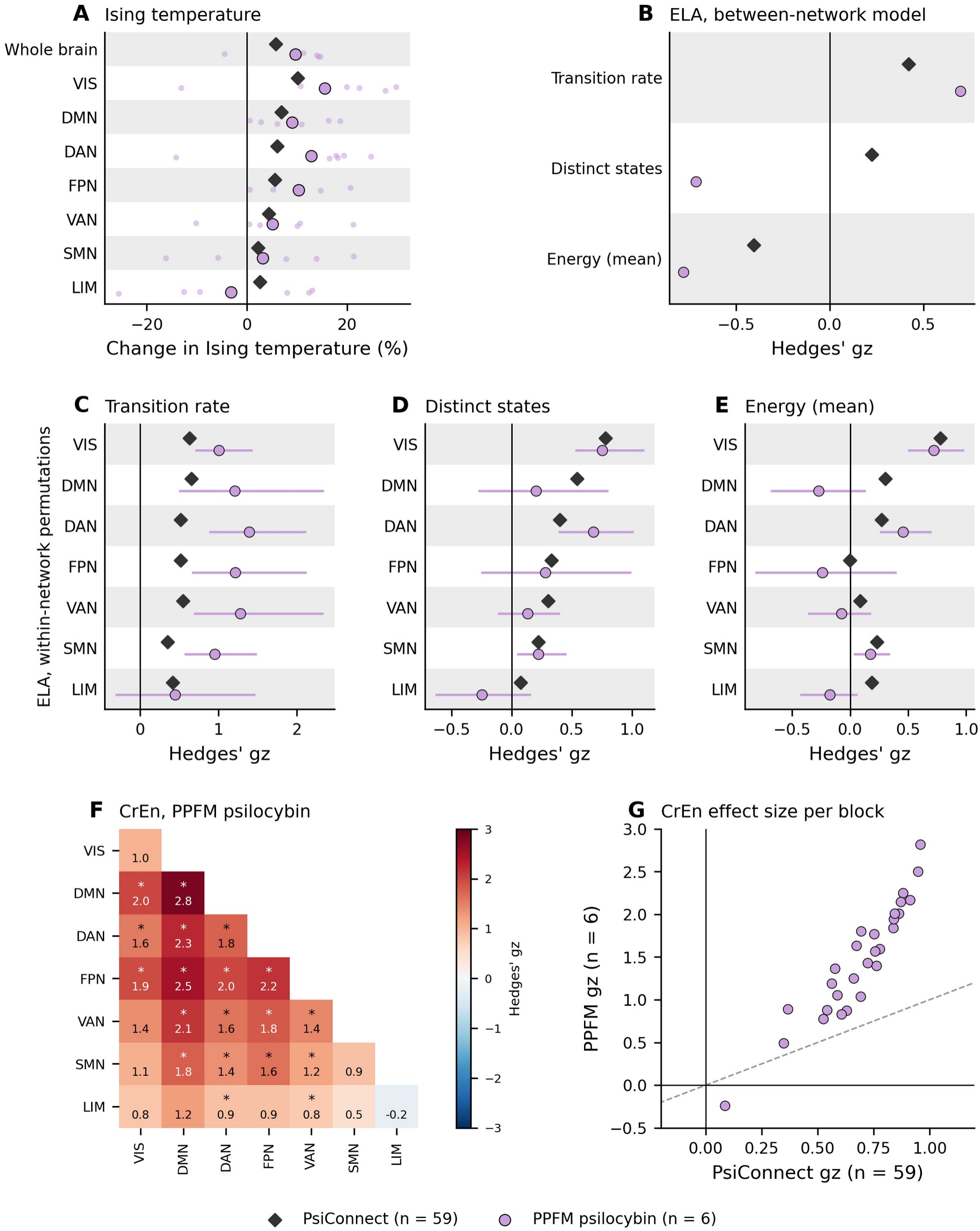
Replication of the psilocybin effects in the PPFM dataset compared with PsiConnect Rest (n = 59). (A) Percentage change in Ising temperature, whole brain and the seven Yeo networks (large circles, PPFM group mean; small dots, individual PPFM participants; diamonds, PsiConnect). (B) Hedges’ gz for the between-network ELA model. (C–E) Hedges’ gz for the within-network ELA node-subset permutations (mean over 500 random 10-node subsets; bars, 2.5–97.5% of subsets) for transition rate, distinct states and mean energy. (F) Hedges’ gz of CrEn for the 28 within- and between-network blocks (* p-FDR < 0.05 across the 28 blocks). (G) CrEn effect sizes in PPFM against PsiConnect for each block (dashed line, identity).

Whole-brain Ising temperature increased during psilocybin by 9.7% (gz = 1.11, 5 of 6 participants; PsiConnect +5.8%, gz = 0.60) (Figure 7A). At the network level, the increase was larger than in PsiConnect in VIS (+15.6% vs +10.2%), DAN (+12.8% vs +6.0%), FPN (+10.3% vs +5.6%) and DMN (+9.1% vs +6.9%), and comparable in VAN (+5.2% vs +4.4%) and SMN (+3.1% vs +2.3%). DMN and FPN increased in all six participants (nominal p = 0.031), but did not survive FDR correction. LIM, which (like SMN) did not change significantly in PsiConnect, did not increase (−3.2%).

In the between-network ELA model, no metric reached significance, but transition rate (gz = 0.70; PsiConnect gz = 0.42) and mean energy (gz = −0.78; PsiConnect gz = −0.40) changed in the same direction as in PsiConnect with larger effect sizes. The number of distinct states, not significant in PsiConnect, changed in the opposite direction (gz = −0.71; PsiConnect gz = 0.22) (Figure 7B). In the 14 within-network top/bottom models, transition rate increased in every model, with effect sizes larger than in PsiConnect in 13 of 14 (median gz = 1.16 vs 0.54); six models were nominally significant, none after FDR correction. Distinct states (11 of 14 models in the PsiConnect direction; median gz = 0.26 vs 0.31) and mean energy (10 of 14; median gz = 0.15 vs 0.24) replicated less consistently. The node-subset permutation analysis (500 random 10-node subsets per network, identical to PsiConnect) confirmed this pattern (Figure 7C–E): transition rate increased in 100% of subsets in every network except DMN (99.6%) and LIM (84%), with mean effect sizes larger than in PsiConnect (gz = 0.44– 1.39 vs 0.35–0.65) and the highest proportions of nominally significant subsets in DAN (76%), DMN (58%) and VAN (56%). Distinct states and mean energy replicated mainly in VIS, SMN and DAN (positive in 99–100% of subsets, gz = 0.18–0.75), but not in LIM or, for mean energy, in DMN, FPN and VAN (positive in 8–32% of subsets).

CrEn showed the most robust replication (Figure 7F–G). Twenty-seven of 28 network blocks changed in the same direction as in PsiConnect and 19 survived FDR correction, with effect sizes about twice those of PsiConnect (median gz = 1.50 vs 0.71). Within-network CrEn increased in all six participants in DAN (gz = 1.77), VAN (gz = 1.43), FPN (gz = 2.17) and DMN (gz = 2.82), and in five of six in VIS (gz = 1.04) and SMN (gz = 0.89), but not in LIM (gz = −0.24), the only non-significant within-network block in PsiConnect. Blocks not surviving correction mostly involved LIM or VIS. Across blocks, effect sizes in PPFM closely tracked those of PsiConnect (Spearman ρ = 0.94; Figure 7G).

## Discussion

Our analyses converge on an increase of the whole brain Ising temperature in three eyes-closed contexts, and a non-significant or marginally significant increase in an eyes-open context, consistent with previous findings [26]. Further analyses showed a task-independent increase of the Ising temperature in all brain networks, except for SMN and LIM, with higher % increase in the VIS and DMN. Using ELA to explore within-networks’ organization of brain states and their temporal exploration, we demonstrated a parallel increase in all tasks and networks of the basin transition rate, with posterior inference supporting a consistent pattern of increase across tasks. The number of states and mean energy trace exhibited context- and network-dependent results, indicating an increase of these metrics for VIS, DMN, and DAN, and stronger and weaker effects in the Music and Movie contexts, respectively. Task-specific posteriors were consistent with this pattern. Paired-group comparisons of the same metrics derived from between-network ELA gave mixed results. The number of distinct states visited did not change in any task, while the significance of the transition-rate and mean energy effects was context-dependent. Posterior inference gave a positive population effect of psilocybin on transition rate, with little evidence that the effect differs across tasks, and a decrease in mean energy trace, with a non-credible effect in meditation.

Higher transition rate under psilocybin indicates that the brain visits and leaves attractors—high-probability, low-energy states—more readily, suggesting a change in temporal organization rather than expansion of the state repertoire. This increase was observed within and between brain networks with little evidence of task heterogeneity, according to posterior distributions. DMN, DAN, and to a lesser extent VIS exhibited a parallel increase of number of visited states and mean energy trace, indicating that they visit more often low-probability, high-energy configurations under psilocybin, possibly reflecting expansion of the state repertoire. In contrast, the between-network model showed a reduction in the mean energy trace. In all tasks, the two energy minima of the between-network landscape were the all-off and all-on configurations. Under psilocybin, participants spent a larger fraction of time exactly at these two minima (rest, music and movie, p ≤ .006; meditation, p = .058), whereas uninterrupted stays within each basin became shorter, consistent with the higher transition rate (Table S10). Importantly, sensitivity analyses performed on a sample of seven participants showed convergent directions and effects size, although few results reached significance due to the small sample size, in particular for the increase of transition rate.

We used CrEn to quantify the similarity of temporal patterns between regional signals, which increased across most network pairs and tasks under psilocybin. These results were closely replicated in the independent sample. The CrEn psilocybin-baseline changes correlated with changes in Ising temperature, transition rate and number of distinct states within networks, and less consistently with mean energy trace. In the between-network model, CrEn correlated most strongly with transition rate in every task, more weakly with distinct states in three tasks, and not with mean energy. These findings suggest that a more disordered brain state, as measured by Ising temperature and ELA, is associated with reduced pattern similarity between brain regions, such that one region’s BOLD activity becomes less predictable from another’s. In particular, CrEn seemed to be more consistently correlated with transition rate than other metrics. Supplementary analysis showed that psilocybin-baseline differences in CrEn are dependent on the retained frequency. These results expands recent findings on the increase of brain entropy under psychedelic drugs [31].

Finally, we found modest evidence that these metrics relate to ego dissolution experienced during scanning. The change of Ising temperature in whole-brain and in four networks correlated with the EDI score rated immediately after the MRI, as did within-network mean energy in VIS and SMN. In the between-network model, the number of distinct states was also positively associated with EDI, with no evidence that the slope differed across tasks. CrEn and transition rate showed no significant association, and the number of distinct states was not associated within networks. The same questionnaire administered at the end of the session was not significantly associated with any measure, suggesting that the association is affected by rating’s timing.

This study has several limitations. First, between-network results should be interpreted with caution given the coarse parcellation (seven nodes). In additional analyses, a 13-network Gordon model reproduced the lower energy results, but not the higher transition rate. A finer parcellation, however, does not guarantee a more accurate model, given the data-hungry nature of MEM[16]. Furthermore, tasks differed in time-length (Rest = 505 volumes; Meditation = 405; Music = 728; Movie = 372). Because the number of samples constrains the precision of MEM fits and of the derived metrics (the number of visited states in particular, which scales with run length), absolute metric values are not comparable across tasks. Comparisons were therefore restricted to within-task, paired contrasts, in which both sessions share the same length. Nonetheless, the longest task (music) showed overall more significant and stronger effects than the shortest (movie). Therefore it cannot be ruled out that differences across tasks may partly reflect differences in estimation precision, even though results on the number of states were replicated after matching the tasks’ length, and posterior distributions exhibited in general high overlap across tasks for most networks/metrics. In addition, task duration is confounded with eye state (eyes open/closed) and stimulus content, which cannot be dissociated in the present design. Similar considerations apply to CrEn, whose estimates also depend on the number of samples (although matching the tasks’ length left the results unchanged, see Figure S20). Notably, whereas the previous study [23]found opposite patterns of functional connectivity change under psilocybin between eyes-open and eyes-closed conditions, in the present work most effects shared the same direction across tasks. If confirmed, this may indicate that MEM and CrEn capture aspects of psilocybin’s effects that differ from those described by functional connectivity.

## Data availability

All data analysed in this study come from the PsiConnect dataset, which is publicly available on OpenNeuro (https://openneuro.org/datasets/ds006110) and described in [28]. The Psilocybin Precision Functional Mapping used as independent sample is also available on OpenNeuro (https://openneuro.org/datasets/ds006072/versions/1.2.0) and described in [13]The preprocessing and denoising code is available at https://github.com/razilab/psiconnect. Maximum entropy models and energy landscape analysis used elapy (https://github.com/okumakito/elapy), with the modifications described by [27]. Ising temperature was estimated with the code released by [26] (https://github.com/giulioruffini/LSD-paper-code-Ruffini-et-al.-2022). Bayesian hierarchical models were fitted with PyMC [36] and summarised with ArviZ [37]. The custom code for this study is available at https://github.com/gpdm94/psilocybin_ELA.

## Acknowledgment

This work was supported by the National Institute on Aging (R01AG070227, R01AG081693).

