## Supplementary Materials for "Psilocybin reshapes the brain’s dynamical landscape across functional networks and task contexts"

**ELA**

MEM parameters were estimated separately for each task with a two-stage procedure applied to binarized state vectors (each ROI or network signal z-scored within scan and thresholded at zero) concatenated across all final paired scans. In the first stage, pseudo-likelihood estimation was used to obtain initial parameter values (small random initialization; learning rate α = 0.5; maximum 1,000 iterations), with the diagonal of the interaction matrix J fixed at zero. In the second stage, these estimates initialized exact maximum-likelihood estimation via L-BFGS-B, minimizing the squared discrepancies between model-predicted and observed first-order means and second-order co-activations across all 2ⁿ states (maximum 5,000 iterations; ftol = 10⁻⁶). J was parameterized by its upper-triangular entries and symmetrized. No explicit regularization was applied: each 10-ROI network model has 55 free parameters (observation-to-parameter ratio 1:761–1:1,446 across tasks), and the between-network model has 28 (1:1,494–1:2,840). Network-level metrics were averaged over 500 randomly selected 10-ROI subsets per network to ensure robustness to node selection. Because parameters were estimated from a single model per task, fitted to state vectors pooled across all participants and both sessions, the energy landscape reflects the shared structure of the full sample rather than being shaped by any individual. Model fit was assessed with the KL-divergence-based accuracy index of Ezaki et al (https://doi.org/10.1098/rsta.2016.0287). For the between-network models (one per task), accuracy averaged 0.995 (range 0.994–0.996). For the fixed top/bottom models (the 10 ROIs with the highest and lowest switching rate in each network; 56 models across tasks), accuracy averaged 0.975 (range 0.925–0.989). For the permutation analysis, accuracy was first averaged across the 500 random 10-ROI subsets for each network and task; these averages had a mean of 0.977 (range 0.937–0.988) across the 7 networks and 4 tasks.

**Sensitivity analyses**

**Preprocessing**

Resting-state fMRI images were acquired using echo-planar imaging sequences with 2 mm isotropic voxels, multiband, multi-echo 5 (times to echo: 14.20, 38.93, 63.66, 88.39, 113.12 ms), repetition time 1,761 ms, flip angle of 68° and in-plane acceleration104 (IPAT or grappa) of 2. This sequence acquired 72 axial slices (144 mm coverage). Each resting scan included 510 frames as well as three frames at the end used to provide estimate electronic noise, which were removed before preprocessing.

Data were preprocessed with fMRIPrep 25.1.4 using the same options as the main dataset. This included FreeSurfer surface reconstruction, susceptibility distortion correction with spin-echo field maps acquired in opposite phase-encoding directions, and output of each echo separately. All sessions were normalized to MNI152NLin2009cAsym. The first three volumes of every run were discarded as non-steady-state, leaving 507 volumes per run (about 14.9 minutes).

Multi-echo data were denoised with tedana 0.0.12. Echoes were optimally combined, and multi-echo ICA was used to identify and reject non-BOLD components. The denoised optimally combined series were resampled to MNI space. Data were cleaned using on SPM12 using a general linear model. Regressors included framewise displacement, white-matter and cerebrospinal-fluid signals and the time courses of the tedana-rejected components. We applied a 1/1000 Hz high-pass filter and no global signal regression. The residual time series were projected onto the fsLR 32k midthickness surface, and averaged within the 300 cortical parcels of the Schaefer 7-network atlas.

| Task | Usual length | Shorter scans |
| --- | --- | --- |
| Rest | 499 frames | None |
| Meditation | 400 frames | sub-PC001 and sub-PC002, psilocybin session: 367 frames |
| Music | 723 frames | None |
| Movie | 367 frames | sub-PC212, psilocybin session: 357 frames |

**Table S1.** Scan length per task. Number of frames per run after removal of the five initial dummy frames (TR = 0.91 s), and runs shorter than the usual length for their task.

| Model | Nodes | Free parameters |
| --- | --- | --- |
| Network models (10-ROI subsets, 500 random draws per network) | 10 | 10 + 45 = 55 |
| Between-network model | 7 | 7 + 21 = 28 |

**Table S2.** Size of the pairwise maximum entropy models. Number of nodes N and of free parameters (N local fields h_i_ plus N(N − 1)/2 pairwise couplings J_ij_) for each model type.

| Task | Observations | 10-ROI models (55 parameters) | Between-network (28 parameters) |
| --- | --- | --- | --- |
| Rest | 58,882 | 1:1,071 | 1:2,103 |
| Meditation | 46,334 | 1:842 | 1:1,655 |
| Music | 79,532 | 1:1,446 | 1:2,840 |
| Movie | 41,828 | 1:761 | 1:1,494 |

**Table S3.** Observations available for model estimation. Number of binarized frames pooled across subjects and both sessions for each task, and ratio of free parameters to observations for the 10-ROI network models (55 parameters) and the between-network model (28 parameters).

**A. Between-network model**

| Task | Baseline mean | | Psilocybin mean | | d_z_ | | q (FDR) | |
| --- | --- | --- | --- | --- | --- | --- | --- | --- |
|  | Full | 367 | Full | 367 | Full | 367 | Full | 367 |
| Rest | 89.8 | 81.2 | 91.9 | 82.6 | 0.227 | 0.142 | 0.100 | 0.248 |
| Meditation | 83.5 | 81.6 | 85.0 | 82.6 | 0.134 | 0.088 | 0.423 | 0.712 |
| Music | 100.1 | 81.5 | 99.8 | 80.5 | -0.043 | -0.129 | 0.625 | 0.388 |

**B. Top- and bottom-switching models**

| Network | Switching | Rest | | | | Meditation | | | | Music | | | |
| --- | --- | --- | --- | --- | --- | --- | --- | --- | --- | --- | --- | --- | --- |
|  |  | d_z_ | | q (FDR) | | d_z_ | | q (FDR) | | d_z_ | | q (FDR) | |
|  |  | Full | 367 | Full | 367 | Full | 367 | Full | 367 | Full | 367 | Full | 367 |
| VIS | Top | 0.793 | 0.688 | **<0.001** | **<0.001** | 0.461 | 0.446 | **0.001** | **<0.001** | 0.982 | 0.834 | **<0.001** | **<0.001** |
|  | Bottom | 0.863 | 0.732 | **<0.001** | **<0.001** | 0.935 | 0.914 | **<0.001** | **<0.001** | 1.347 | 1.172 | **<0.001** | **<0.001** |
| DMN | Top | 0.163 | 0.172 | 0.220 | 0.167 | 0.276 | 0.283 | **0.022** | **0.023** | 0.430 | 0.468 | **0.005** | **0.003** |
|  | Bottom | 0.956 | 0.831 | **<0.001** | **<0.001** | 0.641 | 0.546 | **<0.001** | **<0.001** | 1.013 | 0.863 | **<0.001** | **<0.001** |
| DAN | Top | 0.320 | 0.361 | 0.051 | **0.029** | 0.246 | 0.238 | 0.069 | 0.075 | 0.589 | 0.511 | **<0.001** | **<0.001** |
|  | Bottom | 0.457 | 0.436 | **0.003** | **0.004** | 0.296 | 0.313 | 0.069 | 0.074 | 0.832 | 0.701 | **<0.001** | **<0.001** |
| FPN | Top | 0.142 | 0.094 | 0.323 | 0.327 | 0.068 | 0.119 | 0.676 | 0.380 | 0.336 | 0.112 | **0.038** | 0.576 |
|  | Bottom | 0.612 | 0.624 | **<0.001** | **<0.001** | 0.609 | 0.598 | **<0.001** | **<0.001** | 0.663 | 0.587 | **<0.001** | **<0.001** |
| VAN | Top | 0.255 | 0.214 | 0.058 | 0.134 | 0.157 | 0.033 | 0.464 | 0.862 | 0.341 | 0.274 | **0.020** | **0.039** |
|  | Bottom | 0.316 | 0.177 | **0.030** | 0.291 | 0.234 | 0.245 | 0.252 | 0.245 | 0.359 | 0.371 | **0.011** | **0.020** |
| SMN | Top | 0.235 | 0.172 | 0.111 | 0.244 | 0.117 | 0.117 | 0.874 | 0.750 | 0.513 | 0.438 | **<0.001** | **0.001** |
|  | Bottom | 0.349 | 0.318 | **0.046** | **0.041** | 0.416 | 0.414 | **0.009** | **0.008** | 0.375 | 0.418 | **0.012** | **0.008** |
| LIM | Top | -0.024 | -0.004 | 0.777 | 0.886 | -0.250 | -0.267 | 0.118 | 0.089 | 0.083 | 0.016 | 0.327 | 0.577 |
|  | Bottom | 0.181 | 0.187 | 0.407 | 0.371 | 0.219 | 0.170 | **0.025** | 0.090 | 0.181 | 0.105 | 0.150 | 0.511 |

**C. Permutation analysis (500 draws)**

| Network | Rest | | | | Meditation | | | | Music | | | |
| --- | --- | --- | --- | --- | --- | --- | --- | --- | --- | --- | --- | --- |
|  | Mean d_z_ | | % draws p < 0.05 | | Mean d_z_ | | % draws p < 0.05 | | Mean d_z_ | | % draws p < 0.05 | |
|  | Full | 367 | Full | 367 | Full | 367 | Full | 367 | Full | 367 | Full | 367 |
| VIS | 0.789 | 0.716 | 100.0 | 100.0 | 0.687 | 0.688 | 100.0 | 100.0 | 1.107 | 0.963 | 100.0 | 100.0 |
| DMN | 0.549 | 0.479 | 95.6 | 93.6 | 0.611 | 0.597 | 97.8 | 98.2 | 0.694 | 0.597 | 99.2 | 97.6 |
| DAN | 0.405 | 0.380 | 95.8 | 96.6 | 0.326 | 0.315 | 74.0 | 68.0 | 0.814 | 0.658 | 100.0 | 100.0 |
| FPN | 0.333 | 0.300 | 67.0 | 62.8 | 0.279 | 0.287 | 51.8 | 55.6 | 0.485 | 0.405 | 93.4 | 86.8 |
| VAN | 0.307 | 0.223 | 76.4 | 40.8 | 0.151 | 0.108 | 3.2 | 0.6 | 0.367 | 0.268 | 83.8 | 48.4 |
| SMN | 0.225 | 0.195 | 11.0 | 5.4 | 0.231 | 0.224 | 12.6 | 11.0 | 0.493 | 0.386 | 98.6 | 89.8 |
| LIM | 0.075 | 0.073 | 0.2 | 0.2 | -0.026 | -0.020 | 0.0 | 0.0 | 0.114 | 0.076 | 5.8 | 3.6 |

**D. Bayesian hierarchical models**

| Model | μ_β_ [95% HDI] | | pd | | P(all β_t_ same sign) | | 367 frames:  max R̂ | 367 frames:  divergences |
| --- | --- | --- | --- | --- | --- | --- | --- | --- |
|  | Full | 367 | Full | 367 | Full | 367 |  |  |
| Between-network | 0.003  [-0.047, 0.049] | -0.002  [-0.052, 0.044] | 0.590 | 0.546 | 0.201 | 0.195 | 1.00 | 8 |
| VIS | 0.127  [-0.001, 0.242] | 0.114  [0.009, 0.220] | 0.978 | 0.978 | 0.995 | 0.996 | 1.00 | 3 |
| DMN | 0.049  [0.016, 0.079] | 0.046  [0.015, 0.077] | 0.988 | 0.989 | 0.996 | 0.995 | 1.00 | 2 |
| DAN | 0.054  [0.014, 0.096] | 0.049  [0.017, 0.082] | 0.985 | 0.991 | 0.997 | 0.998 | 1.00 | 3 |
| FPN | 0.028  [-0.004, 0.058] | 0.024  [-0.009, 0.055] | 0.968 | 0.955 | 0.897 | 0.890 | 1.00 | 5 |
| VAN | 0.022  [-0.017, 0.059] | 0.016  [-0.016, 0.046] | 0.933 | 0.900 | 0.764 | 0.691 | 1.00 | 2 |
| SMN | 0.029  [-0.068, 0.111] | 0.026  [-0.062, 0.110] | 0.825 | 0.815 | 0.180 | 0.200 | 1.00 | 6 |
| LIM | -0.003  [-0.040, 0.031] | -0.004  [-0.039, 0.032] | 0.582 | 0.636 | 0.156 | 0.227 | 1.00 | 2 |

**Table S4.** Duration-matched sensitivity analysis for the number of distinct states. Every baseline and psilocybin scan of the rest, meditation and music tasks was truncated to its first 367 frames (the length of the movie run, the shortest task) before binarization, model fitting and computation of the metrics; movie scans were already ≤ 367 frames and were left unchanged, so movie is not shown. Full, results of the main analysis (full-length runs: 499, 400 and 723 frames for rest, meditation and music); 367, duration-matched results. (A) Between-network model: mean number of distinct states in each session, Cohen's d_z_ (psilocybin − baseline) and Wilcoxon q-values, BH-FDR corrected within the model across its three metrics, as in the main analysis. (B) Top- and bottom-switching models (same 10 regions per network as in the main analysis): Cohen's d_z_ and Wilcoxon q-values, BH-FDR corrected within each task and network across the three metrics of the top- and bottom-switching models (family of six), as in the main analysis. (C) Permutation analysis (500 random 10-region subsets per network): mean Cohen's d_z_ across draws and percentage of draws with a significant Wilcoxon test (p < 0.05) in the same direction as the mean effect. (D) Bayesian hierarchical models (as in Tables S5 and S6, negative binomial likelihood, log scale), refit on the duration-matched data: population effect μ_β_ [95% HDI], probability of direction (pd), posterior probability that the psilocybin effect has the same sign in all four tasks, and convergence diagnostics of the duration-matched fits (8,000 draws). q < 0.05 in bold.

| Metric | μ_β_  [95% HDI] | pd | σ_β_ | P(all β_t_ > 0) | P(all β_t_ < 0) | β_t_ [95% HDI] | | | | Max R̂ | Min bulk ESS | Min tail ESS | Divergences  (of 8,000) |
| --- | --- | --- | --- | --- | --- | --- | --- | --- | --- | --- | --- | --- | --- |
|  |  |  |  |  |  | Rest | Meditation | Music | Movie |  |  |  |  |
| Distinct states | 0.003  [-0.047, 0.049] | 0.590 | 0.021 | 0.201 | 0.090 | 0.013  [-0.021, 0.051] | 0.010  [-0.026, 0.046] | 0.000  [-0.034, 0.034] | -0.009  [-0.050, 0.028] | 1.00 | 1501 | 1544 | 5 |
| Transition rate | 0.020  [0.008, 0.031] | 0.996 | 0.004 | 0.995 | 0.000 | 0.021  [0.010, 0.032] | 0.021  [0.010, 0.032] | 0.019  [0.007, 0.030] | 0.020  [0.009, 0.032] | 1.00 | 2802 | 3692 | 0 |
| Energy mean | -0.148  [-0.251, -0.039] | 0.992 | 0.066 | 0.000 | 0.975 | -0.142  [-0.221, -0.060] | -0.098  [-0.183, -0.002] | -0.157  [-0.240, -0.074] | -0.201  [-0.299, -0.113] | 1.00 | 2592 | 2809 | 0 |

**Table S5.** Bayesian hierarchical model of the psilocybin effect on the between-network MEM metrics. One model per metric, fitted to the four tasks jointly. μ_β_, population-level psilocybin effect (posterior mean [95% highest-density interval, HDI]); pd, probability of direction of μ_β_; σ_β_, between-task SD of the psilocybin effect (posterior median); β, task-specific psilocybin effects (posterior mean [95% HDI]); P(all β_t_ > 0) and P(all β_t_ < 0), posterior probability that the psilocybin effect has the same sign in all four tasks. Distinct states were modelled with a negative binomial likelihood, so effects are on the log scale (log ratio psilocybin/baseline); transition rate and energy mean were modelled with a Gaussian likelihood, so effects are in the units of the metric. An effect was considered credible when its 95% HDI excluded 0. Convergence diagnostics: maximum R̂, minimum bulk and tail effective sample size (ESS), and number of divergent transitions out of 8,000 posterior draws (4 chains × 2,000).

| Network | Metric | μ_β_  [95% HDI] | pd | σ_β_ | P(all β_t_ > 0) | P(all β_t_ < 0) | β_t_ [95% HDI] | | | | Max R̂ | Min bulk ESS | Min tail ESS | Divergences  (of 8,000) |
| --- | --- | --- | --- | --- | --- | --- | --- | --- | --- | --- | --- | --- | --- | --- |
|  |  |  |  |  |  |  | Rest | Meditation | Music | Movie |  |  |  |  |
| VIS | Distinct states | 0.127  [-0.001, 0.242] | 0.978 | 0.074 | 0.995 | 0.000 | 0.132  [0.090, 0.173] | 0.133  [0.090, 0.173] | 0.178  [0.132, 0.222] | 0.060  [0.011, 0.106] | 1.00 | 2683 | 3252 | 1 |
| DMN | Distinct states | 0.049  [0.016, 0.079] | 0.988 | 0.013 | 0.996 | 0.000 | 0.051  [0.029, 0.072] | 0.053  [0.031, 0.076] | 0.054  [0.033, 0.076] | 0.040  [0.012, 0.063] | 1.00 | 1916 | 1818 | 14 |
| DAN | Distinct states | 0.054  [0.014, 0.096] | 0.985 | 0.019 | 0.997 | 0.000 | 0.055  [0.029, 0.080] | 0.048  [0.021, 0.075] | 0.070  [0.043, 0.101] | 0.047  [0.018, 0.075] | 1.00 | 1624 | 1583 | 2 |
| FPN | Distinct states | 0.028  [-0.004, 0.058] | 0.968 | 0.013 | 0.897 | 0.000 | 0.029  [0.009, 0.052] | 0.026  [0.003, 0.047] | 0.034  [0.013, 0.058] | 0.018  [-0.008, 0.042] | 1.00 | 1670 | 1867 | 13 |
| VAN | Distinct states | 0.022  [-0.017, 0.059] | 0.933 | 0.015 | 0.764 | 0.000 | 0.028  [0.004, 0.054] | 0.020  [-0.005, 0.045] | 0.028  [0.003, 0.053] | 0.012  [-0.016, 0.039] | 1.00 | 1736 | 1653 | 11 |
| SMN | Distinct states | 0.029  [-0.068, 0.111] | 0.825 | 0.055 | 0.180 | 0.000 | 0.037  [-0.001, 0.075] | 0.040  [0.002, 0.078] | 0.060  [0.020, 0.099] | -0.020  [-0.066, 0.023] | 1.00 | 2440 | 3139 | 0 |
| LIM | Distinct states | -0.003  [-0.040, 0.031] | 0.582 | 0.018 | 0.071 | 0.156 | 0.003  [-0.019, 0.027] | -0.003  [-0.027, 0.021] | 0.005  [-0.018, 0.029] | -0.016  [-0.044, 0.012] | 1.00 | 1628 | 1868 | 4 |
| VIS | Transition rate | 0.044  [0.031, 0.057] | 0.999 | 0.005 | 1.000 | 0.000 | 0.043  [0.031, 0.054] | 0.045  [0.035, 0.057] | 0.047  [0.036, 0.061] | 0.043  [0.031, 0.054] | 1.00 | 3239 | 3269 | 3 |
| DMN | Transition rate | 0.036  [0.028, 0.044] | 1.000 | 0.003 | 1.000 | 0.000 | 0.036  [0.029, 0.044] | 0.038  [0.030, 0.046] | 0.036  [0.029, 0.044] | 0.035  [0.027, 0.043] | 1.00 | 2429 | 3867 | 0 |
| DAN | Transition rate | 0.035  [0.025, 0.045] | 1.000 | 0.004 | 1.000 | 0.000 | 0.034  [0.024, 0.043] | 0.034  [0.024, 0.044] | 0.038  [0.028, 0.048] | 0.036  [0.027, 0.046] | 1.00 | 3190 | 4238 | 0 |
| FPN | Transition rate | 0.027  [0.018, 0.036] | 0.999 | 0.005 | 1.000 | 0.000 | 0.027  [0.019, 0.036] | 0.028  [0.021, 0.037] | 0.030  [0.022, 0.039] | 0.024  [0.015, 0.033] | 1.00 | 2353 | 3860 | 1 |
| VAN | Transition rate | 0.026  [0.017, 0.034] | 1.000 | 0.003 | 1.000 | 0.000 | 0.026  [0.018, 0.034] | 0.025  [0.016, 0.033] | 0.026  [0.018, 0.034] | 0.026  [0.018, 0.035] | 1.00 | 2684 | 4055 | 0 |
| SMN | Transition rate | 0.023  [0.010, 0.035] | 0.997 | 0.006 | 0.997 | 0.000 | 0.023  [0.012, 0.034] | 0.025  [0.014, 0.036] | 0.027  [0.015, 0.039] | 0.019  [0.006, 0.030] | 1.00 | 3033 | 3952 | 0 |
| LIM | Transition rate | 0.027  [0.016, 0.039] | 0.999 | 0.005 | 1.000 | 0.000 | 0.028  [0.017, 0.037] | 0.029  [0.018, 0.039] | 0.030  [0.020, 0.041] | 0.024  [0.011, 0.034] | 1.00 | 3101 | 4683 | 0 |
| VIS | Energy mean | 0.329  [0.100, 0.515] | 0.993 | 0.158 | 0.993 | 0.000 | 0.368  [0.261, 0.483] | 0.400  [0.285, 0.511] | 0.456  [0.340, 0.577] | 0.160  [0.036, 0.289] | 1.00 | 3053 | 3606 | 0 |
| DMN | Energy mean | 0.086  [0.044, 0.129] | 0.998 | 0.021 | 0.999 | 0.000 | 0.082  [0.042, 0.118] | 0.100  [0.060, 0.146] | 0.088  [0.049, 0.130] | 0.077  [0.032, 0.114] | 1.00 | 2901 | 3963 | 0 |
| DAN | Energy mean | 0.101  [0.041, 0.162] | 0.994 | 0.028 | 0.995 | 0.000 | 0.098  [0.045, 0.153] | 0.102  [0.047, 0.154] | 0.120  [0.062, 0.185] | 0.087  [0.023, 0.139] | 1.00 | 2895 | 4395 | 0 |
| FPN | Energy mean | 0.000  [-0.050, 0.044] | 0.501 | 0.022 | 0.144 | 0.149 | -0.000  [-0.038, 0.039] | 0.009  [-0.029, 0.051] | 0.008  [-0.030, 0.050] | -0.016  [-0.061, 0.025] | 1.00 | 3037 | 4056 | 0 |
| VAN | Energy mean | 0.020  [-0.042, 0.079] | 0.783 | 0.027 | 0.461 | 0.038 | 0.024  [-0.031, 0.083] | 0.020  [-0.033, 0.078] | 0.031  [-0.029, 0.092] | 0.006  [-0.056, 0.065] | 1.00 | 3116 | 3518 | 6 |
| SMN | Energy mean | 0.104  [-0.057, 0.274] | 0.918 | 0.119 | 0.394 | 0.000 | 0.117  [0.017, 0.219] | 0.147  [0.043, 0.250] | 0.185  [0.077, 0.298] | -0.015  [-0.133, 0.102] | 1.00 | 3021 | 2918 | 0 |
| LIM | Energy mean | 0.021  [-0.028, 0.068] | 0.858 | 0.031 | 0.316 | 0.001 | 0.029  [-0.003, 0.062] | 0.027  [-0.007, 0.059] | 0.037  [0.004, 0.073] | -0.010  [-0.047, 0.031] | 1.00 | 2809 | 2614 | 0 |

**Table S6.** Bayesian hierarchical models of the psilocybin effect on the within-network MEM metrics. One model per network and metric, fitted to the subject-level metrics averaged over the 500 random 10-ROI subsets (for distinct states, the averages were truncated to integers for the negative binomial likelihood). Columns as in Table S5. VIS, visual; DMN, default mode; DAN, dorsal attention; FPN, frontoparietal control; VAN, ventral attention/salience; SMN, somatomotor; LIM, limbic.

| Metric | Likelihood | Statistic | Median p | Checks with  p > 0.975 | Checks with  p < 0.025 | Median ratio,  replicated/observed |
| --- | --- | --- | --- | --- | --- | --- |
| Distinct states | Negative binomial | Mean, baseline | 0.499 | 0 | 0 | 1.00 |
|  |  | Mean, psilocybin | 0.496 | 0 | 0 | 1.00 |
|  |  | Mean of change | 0.499 | 0 | 0 | – |
|  |  | SD, baseline | 0.934 | 15 | 4 | 1.17 |
|  |  | SD, psilocybin | 0.950 | 13 | 0 | 1.19 |
|  |  | SD of change | 0.984 | 17 | 0 | 1.26 |
| Transition rate | Gaussian | Mean, baseline | 0.516 | 0 | 0 | 1.00 |
|  |  | Mean, psilocybin | 0.480 | 0 | 0 | 1.00 |
|  |  | Mean of change | 0.470 | 0 | 0 | – |
|  |  | SD, baseline | 0.701 | 1 | 0 | 1.06 |
|  |  | SD, psilocybin | 0.444 | 0 | 0 | 0.99 |
|  |  | SD of change | 0.400 | 0 | 2 | 0.98 |
| Energy mean | Gaussian | Mean, baseline | 0.516 | 0 | 0 | 1.00 |
|  |  | Mean, psilocybin | 0.478 | 0 | 0 | 1.00 |
|  |  | Mean of change | 0.473 | 0 | 0 | – |
|  |  | SD, baseline | 0.680 | 3 | 4 | 1.05 |
|  |  | SD, psilocybin | 0.431 | 3 | 1 | 0.99 |
|  |  | SD of change | 0.450 | 2 | 1 | 0.99 |

**Table S7.** Posterior predictive checks of the Bayesian models in Tables S5 and S6 (negative binomial likelihood for distinct states, Gaussian likelihood for transition rate and energy mean). For each model, one replicated dataset was simulated per posterior draw (8,000 in total) and compared with the observed data on six statistics computed for each task: the mean across subjects in each session, the mean within-subject change (psilocybin − baseline), the between-subject SD in each session and the SD of the within-subject change. Each row summarizes 32 checks (8 models × 4 tasks): the median posterior predictive p-value, P(T_rep_ ≥ T_obs_); the number of checks with p > 0.975 (the model overpredicts the statistic) or p < 0.025 (the model underpredicts it); and the median ratio of the replicated to the observed statistic (not reported for the mean change, whose observed value can be close to 0). All models reproduced the session means and the mean within-subject change, i.e. the quantities that the psilocybin effects estimate. The negative binomial model overpredicted the between-subject variability of distinct states, because the number of distinct states varied less across subjects than the Poisson variance, which is the lower bound of the negative binomial variance; its credible intervals for the psilocybin effect are therefore conservative.

| Parameter | Distinct states (log scale) | | Transition rate (baseline-SD units) | | Energy mean (baseline-SD units) | |
| --- | --- | --- | --- | --- | --- | --- |
|  | Mean [95% HDI] | pd | Mean [95% HDI] | pd | Mean [95% HDI] | pd |
| Global effect (μ) | 0.035 [0.005, 0.066] | 0.988 | 0.810 [0.579, 1.025] | 1.000 | 0.311 [0.059, 0.569] | 0.987 |
| Between-network SD (τ) | 0.028 [0.000, 0.064] | – | 0.238 [0.021, 0.455] | – | 0.270 [0.063, 0.557] | – |
| VIS | 0.056 [-0.002, 0.134] | 0.971 | 0.884 [0.688, 1.080] | 1.000 | 0.576 [0.153, 0.973] | 0.996 |
| DMN | 0.045 [0.019, 0.068] | 0.997 | 1.100 [0.752, 1.368] | 1.000 | 0.504 [0.205, 0.734] | 0.999 |
| DAN | 0.047 [0.018, 0.076] | 0.995 | 0.887 [0.688, 1.116] | 1.000 | 0.414 [0.181, 0.641] | 0.997 |
| FPN | 0.029 [0.007, 0.052] | 0.989 | 0.862 [0.637, 1.072] | 1.000 | 0.081 [-0.173, 0.364] | 0.729 |
| VAN | 0.025 [0.001, 0.050] | 0.978 | 0.738 [0.535, 0.924] | 1.000 | 0.139 [-0.079, 0.383] | 0.896 |
| SMN | 0.032 [-0.008, 0.073] | 0.955 | 0.596 [0.341, 0.872] | 1.000 | 0.290 [-0.003, 0.580] | 0.975 |
| LIM | 0.010 [-0.019, 0.047] | 0.717 | 0.674 [0.450, 0.900] | 1.000 | 0.211 [-0.059, 0.486] | 0.949 |
| Max R̂ | 1.00 |  | 1.00 |  | 1.00 |  |
| Min bulk ESS | 1178 |  | 2895 |  | 2247 |  |
| Divergences (of 8,000) | 0 |  | 0 |  | 0 |  |

**Table S8.** Joint hierarchical model across the seven networks. For each metric, one model was fitted to the within-network data of all seven networks together. The psilocybin effect of each network was drawn from a common distribution with mean μ (global effect) and SD τ (between-network SD), so that network estimates are partially pooled toward the global effect; subject intercepts, task effects, between-task SD and residual variance were network-specific. Transition rate and energy mean were divided by each network's pooled within-task baseline SD, so effects are in baseline-SD units; distinct states are on the log scale (negative binomial likelihood). Posterior mean [95% HDI] and pd; the last three rows report the convergence diagnostics of each model (8,000 posterior draws).

| Contrast | Distinct states (log scale) | | Transition rate (baseline-SD units) | | Energy mean (baseline-SD units) | |
| --- | --- | --- | --- | --- | --- | --- |
|  | Difference [95% HDI] | pd | Difference [95% HDI] | pd | Difference [95% HDI] | pd |
| VIS − DMN | 0.011 [-0.053, 0.084] | 0.591 | -0.216 [-0.536, 0.140] | 0.889 | 0.072 [-0.396, 0.502] | 0.629 |
| VIS − DAN | 0.009 [-0.052, 0.087] | 0.567 | -0.003 [-0.299, 0.264] | 0.504 | 0.162 [-0.296, 0.590] | 0.763 |
| VIS − FPN | 0.027 [-0.037, 0.105] | 0.777 | 0.022 [-0.262, 0.310] | 0.571 | 0.495 [-0.030, 0.961] | 0.969 |
| VIS − VAN | 0.031 [-0.025, 0.118] | 0.803 | 0.146 [-0.119, 0.425] | 0.863 | 0.437 [-0.041, 0.905] | 0.961 |
| VIS − SMN | 0.024 [-0.043, 0.110] | 0.729 | 0.288 [-0.043, 0.611] | 0.951 | 0.286 [-0.198, 0.765] | 0.875 |
| VIS − LIM | 0.046 [-0.018, 0.136] | 0.888 | 0.210 [-0.070, 0.514] | 0.921 | 0.365 [-0.102, 0.867] | 0.923 |
| DMN − DAN | -0.002 [-0.035, 0.034] | 0.556 | 0.214 [-0.126, 0.553] | 0.886 | 0.090 [-0.226, 0.411] | 0.727 |
| DMN − FPN | 0.016 [-0.014, 0.051] | 0.860 | 0.238 [-0.119, 0.583] | 0.902 | 0.423 [-0.008, 0.757] | 0.976 |
| DMN − VAN | 0.020 [-0.014, 0.052] | 0.887 | 0.362 [-0.024, 0.710] | 0.962 | 0.365 [-0.002, 0.700] | 0.974 |
| DMN − SMN | 0.013 [-0.030, 0.061] | 0.745 | 0.504 [-0.009, 0.871] | 0.979 | 0.213 [-0.143, 0.603] | 0.878 |
| DMN − LIM | 0.035 [-0.008, 0.076] | 0.931 | 0.426 [-0.006, 0.784] | 0.972 | 0.293 [-0.073, 0.664] | 0.939 |
| DAN − FPN | 0.018 [-0.017, 0.054] | 0.860 | 0.024 [-0.280, 0.304] | 0.572 | 0.333 [-0.033, 0.667] | 0.961 |
| DAN − VAN | 0.022 [-0.015, 0.060] | 0.883 | 0.148 [-0.124, 0.444] | 0.860 | 0.274 [-0.035, 0.612] | 0.952 |
| DAN − SMN | 0.015 [-0.033, 0.063] | 0.759 | 0.291 [-0.072, 0.603] | 0.947 | 0.123 [-0.232, 0.474] | 0.770 |
| DAN − LIM | 0.037 [-0.010, 0.079] | 0.931 | 0.213 [-0.075, 0.527] | 0.921 | 0.203 [-0.142, 0.554] | 0.881 |
| FPN − VAN | 0.003 [-0.029, 0.035] | 0.597 | 0.124 [-0.156, 0.414] | 0.816 | -0.058 [-0.385, 0.275] | 0.657 |
| FPN − SMN | -0.003 [-0.048, 0.041] | 0.565 | 0.267 [-0.072, 0.599] | 0.933 | -0.210 [-0.601, 0.161] | 0.872 |
| FPN − LIM | 0.018 [-0.020, 0.056] | 0.842 | 0.189 [-0.116, 0.492] | 0.897 | -0.130 [-0.495, 0.217] | 0.783 |
| VAN − SMN | -0.007 [-0.052, 0.041] | 0.630 | 0.143 [-0.166, 0.459] | 0.828 | -0.151 [-0.521, 0.186] | 0.813 |
| VAN − LIM | 0.015 [-0.021, 0.055] | 0.803 | 0.065 [-0.210, 0.355] | 0.687 | -0.071 [-0.413, 0.256] | 0.673 |
| SMN − LIM | 0.022 [-0.020, 0.079] | 0.827 | -0.078 [-0.399, 0.243] | 0.705 | 0.080 [-0.296, 0.481] | 0.664 |

**Table S9.** Pairwise differences between network effects in the joint model of Table S10 (effect of the first network minus effect of the second). Posterior mean [95% HDI] and pd; units as in Table S10. No difference was credible (all 95% HDIs include 0).

| Measure | Rest | | | Meditation | | | Music | | | Movie | | |
| --- | --- | --- | --- | --- | --- | --- | --- | --- | --- | --- | --- | --- |
|  | Baseline | Psilocybin | p | Baseline | Psilocybin | p | Baseline | Psilocybin | p | Baseline | Psilocybin | p |
| Time at the all-off minimum (%) | 12.0 | 14.3 | **0.003** | 12.9 | 14.2 | **0.027** | 12.5 | 14.8 | **0.001** | 8.6 | 12.4 | **<0.001** |
| Time at the all-on minimum (%) | 12.7 | 14.6 | **0.017** | 13.6 | 14.4 | 0.170 | 13.1 | 15.3 | **0.002** | 9.8 | 12.8 | **<0.001** |
| Time at both minima (%) | 24.7 | 28.9 | **0.006** | 26.5 | 28.6 | 0.059 | 25.6 | 30.2 | **0.001** | 18.4 | 25.3 | **<0.001** |
| Occupancy of the all-off basin (%) | 50.7 | 50.0 | **0.0497** | 50.6 | 50.0 | 0.114 | 45.4 | 46.0 | 0.109 | 50.6 | 50.7 | 0.816 |
| Occupancy of the all-on basin (%) | 49.3 | 50.0 | **0.0497** | 47.6 | 48.6 | **0.010** | 49.6 | 49.8 | 0.750 | 49.4 | 49.3 | 0.816 |
| Occupancy of the third basin (%) | – | – | – | 1.8 | 1.4 | **0.008** | 5.1 | 4.2 | **0.022** | – | – | – |
| Mean dwell time in a basin (frames) | 4.25 | 3.87 | **0.003** | 3.93 | 3.63 | **0.025** | 3.65 | 3.45 | 0.081 | 3.88 | 3.64 | **0.022** |
| Mean energy | -1.506 | -1.644 | **0.003** | -1.579 | -1.642 | **0.045** | -1.549 | -1.713 | **<0.001** | -1.155 | -1.393 | **<0.001** |
| Share of the energy change due to the minima (%) |  | 77 |  |  | 77 |  |  | 62 |  |  | 64 |  |

**Table S10.** Attractor states of the between-network energy landscape. In every task, the two energy minima of the between-network model were the all-off (0000000) and all-on (1111111) configurations of the seven networks (energy ≈ −3.5, against a mean of about −1.5); each defines a basin of attraction covering about half of the 128 states. Meditation and music had a third, small basin (minimum 1010100 and 1101000; 3 and 8 states). Time at a minimum, percentage of frames in that exact configuration; basin occupancy, percentage of frames in the basin (any state that descends to that minimum); dwell time, mean number of consecutive frames spent in one basin. Values are means across participants; p, paired Wilcoxon signed-rank test (psilocybin vs baseline), p < 0.05 in bold. The last row gives the share of the mean energy decrease explained by the change in time at the two minima, from the decomposition E = E_other + f_minima × (E_minima − E_other), where f_minima is the fraction of frames at the two minima and E_minima and E_other are the mean energies of frames at and away from them.

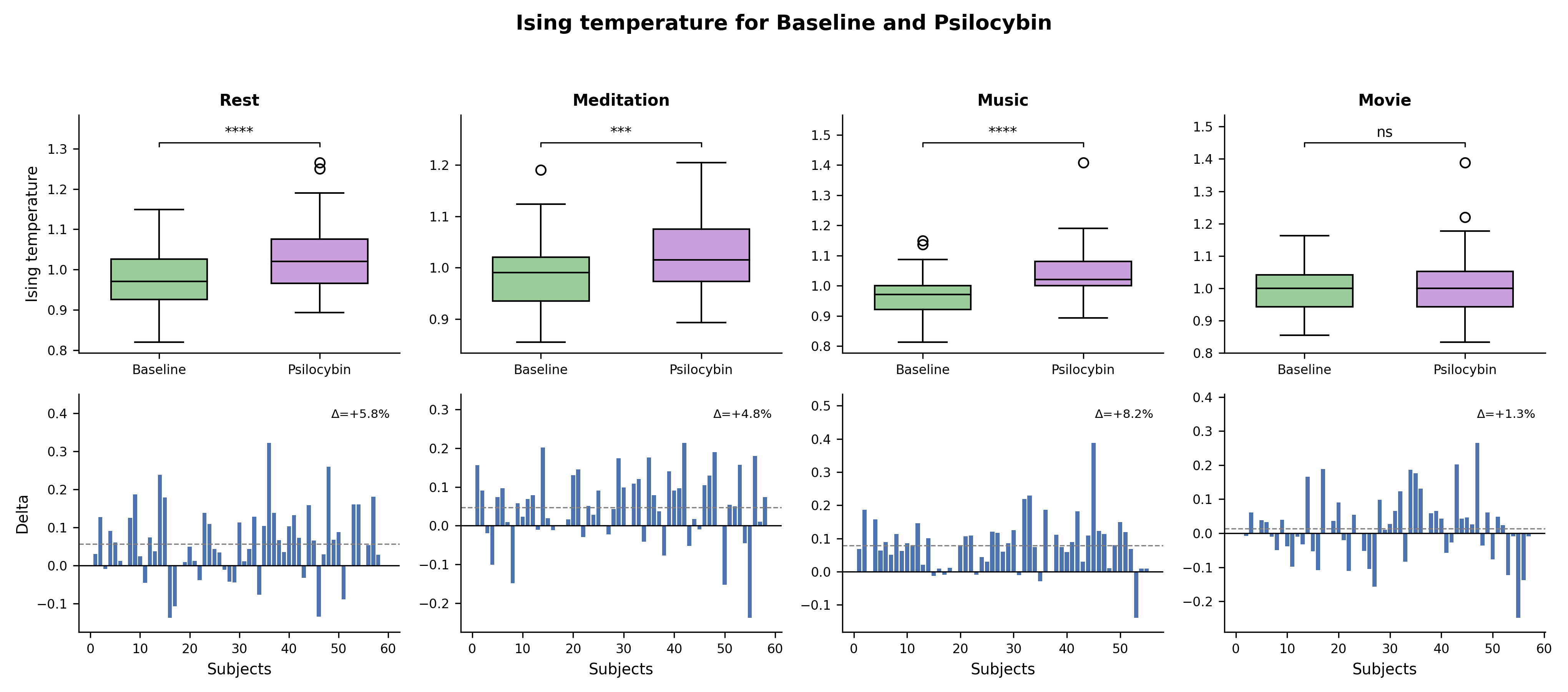
**Figure S1.** Difference in whole-brain Ising temperature between Baseline and Psilocybin conditions, for each task.

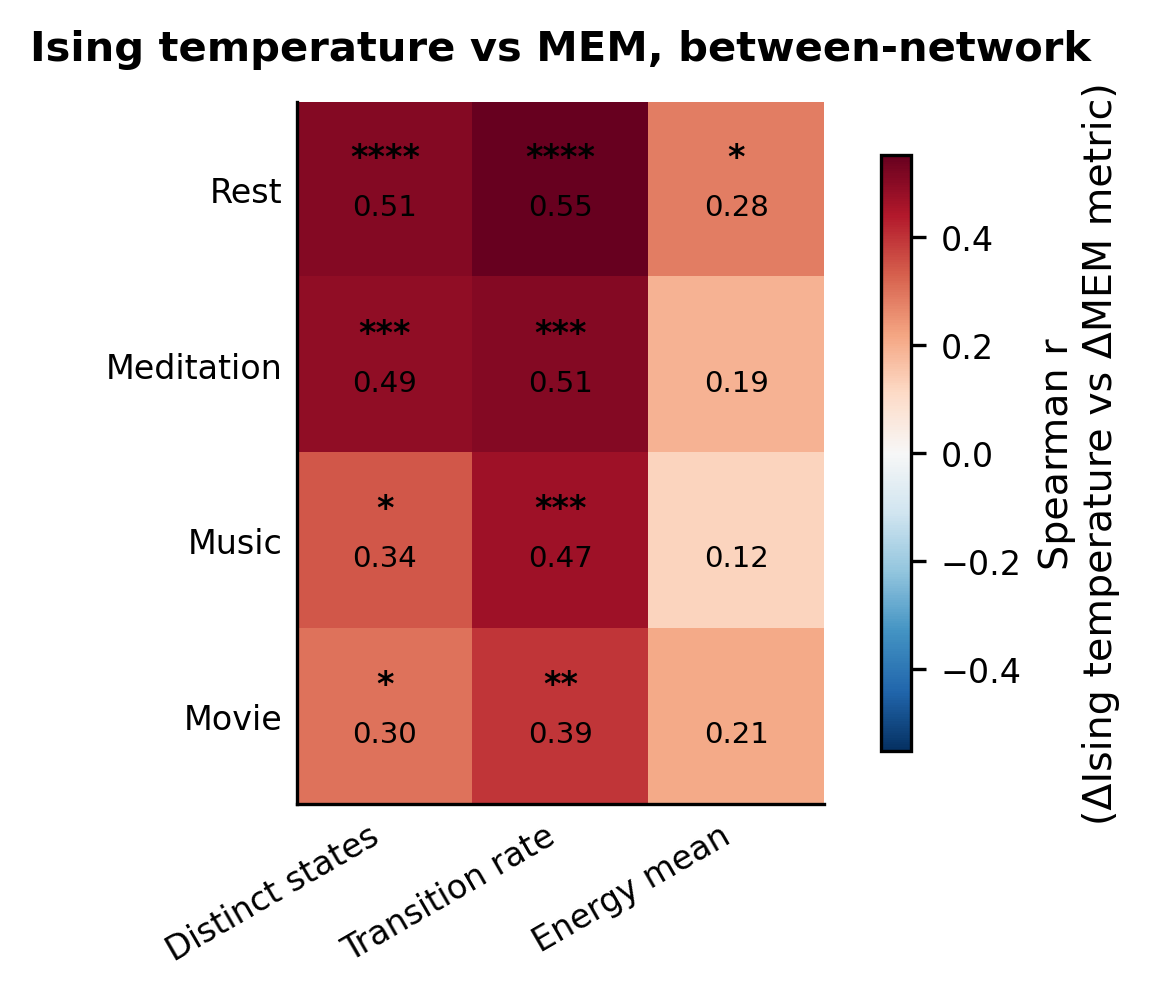
**Figure S2.** Correlations between baseline-psilocybin difference in whole-brain Ising temperature and between-networks ELA metrics. * = p-FDR < 0.05; ** = p-FDR < 0.01; *** = p-FDR < 0.001; **** = p-FDR < 0.0001.

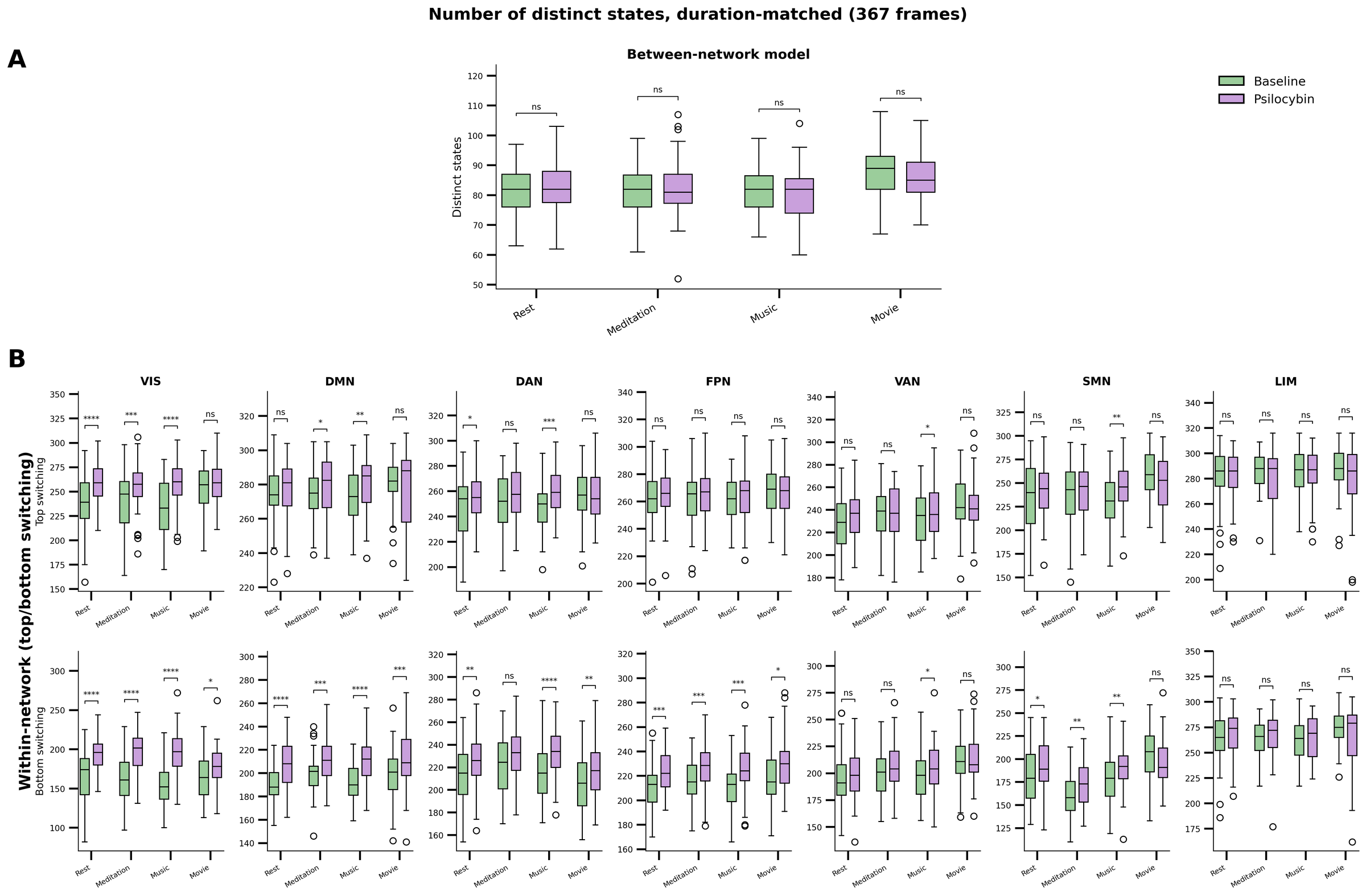

**Figure S3.** Duration-matched analysis (rest, meditation and music runs truncated to 367 frames; movie runs unchanged): number of distinct states at baseline and psilocybin. (A) Between-network model. (B) Within-network top- and bottom-switching models (rows) for each network (columns); each panel shows the four tasks. Wilcoxon signed-rank tests, BH-FDR corrected as in the main analysis (A: within the model across its three metrics; B: within each task and network across the three metrics of the top- and bottom-switching models). ns = not significant; * = q < 0.05; ** = q < 0.01; *** = q < 0.001; **** = q < 0.0001. Statistics in Table S4.

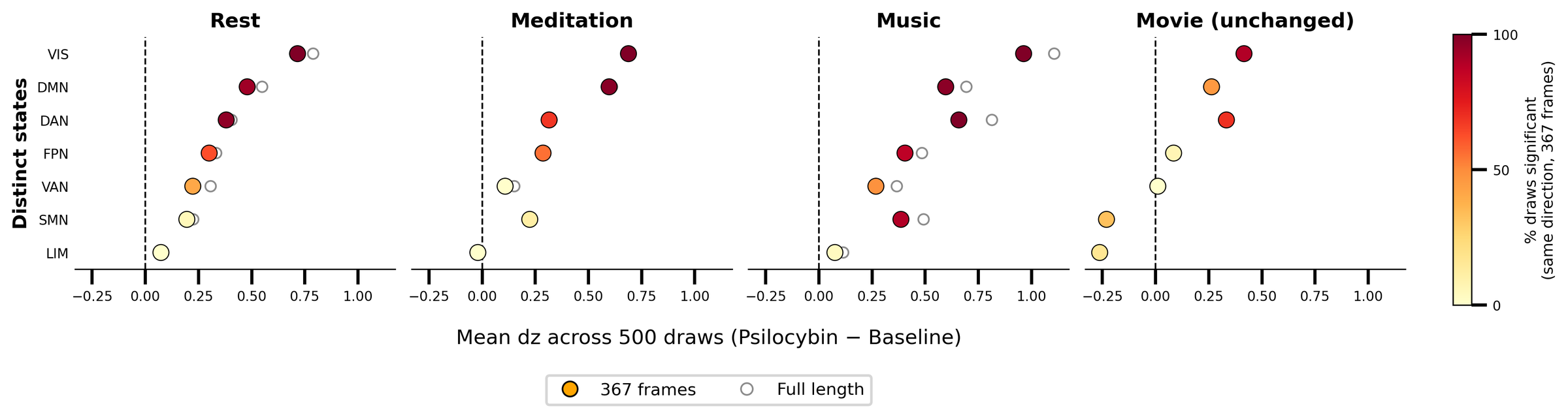

**Figure S4.** Duration-matched permutation analysis (500 random 10-region subsets per network, 367 frames): mean Cohen's dz (psilocybin − baseline) of the number of distinct states across draws. Fill color, percentage of draws with a significant Wilcoxon test (p < 0.05) in the same direction; open gray circles, full-length results (Figure 3A). Movie runs were not truncated.

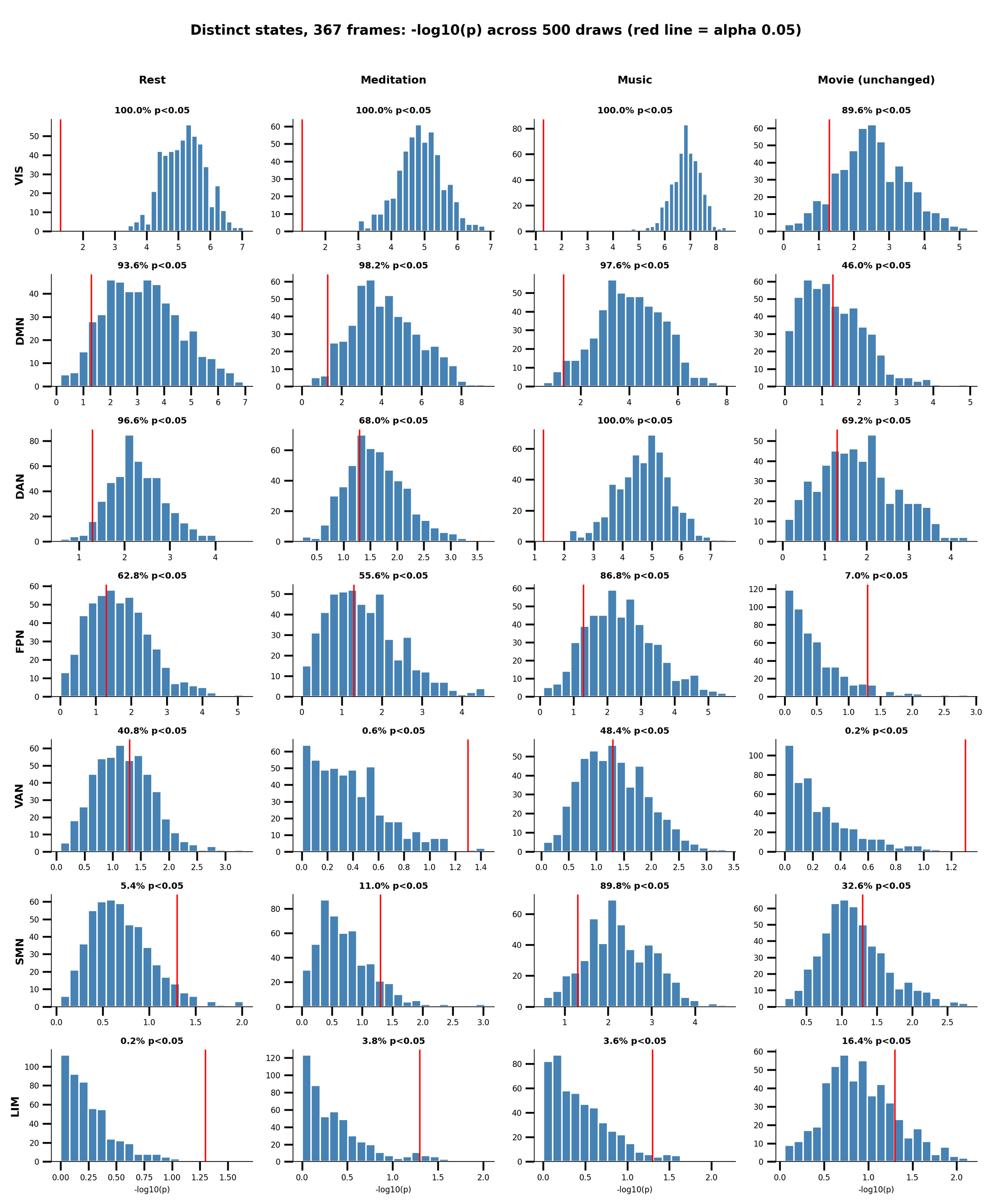

**Figure S5.** Duration-matched permutation analysis (367 frames): distribution of −log10(p) of the Wilcoxon tests on the number of distinct states across the 500 draws, for each network and task. Red line, p = 0.05; panel titles, percentage of draws with p < 0.05. Movie runs were not truncated.

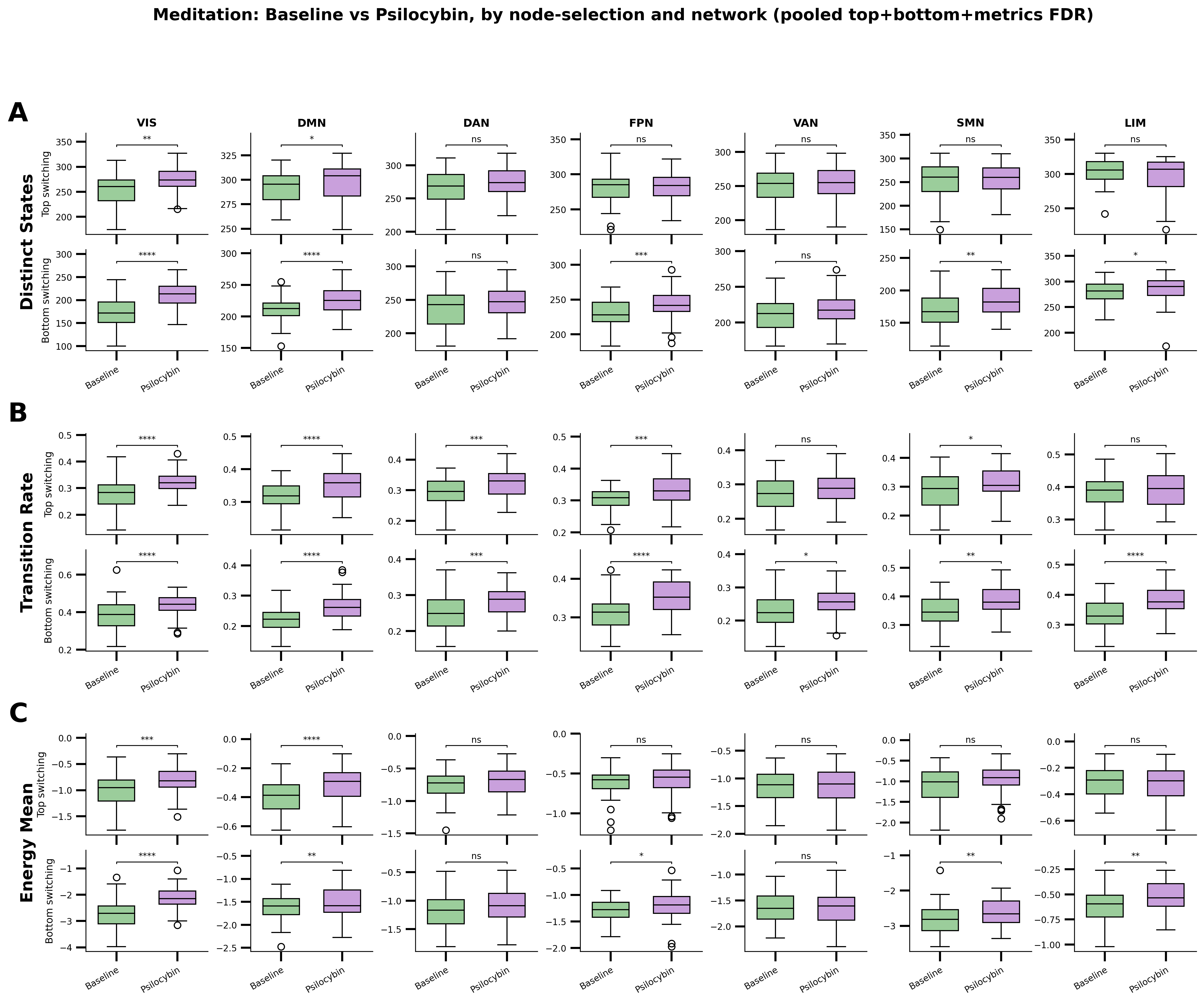
**Figure S6.** Within-networks ELA in the meditation task. Distribution of the ELA-derived metrics in Baseline and Psilocybin conditions in each network in the Meditation task. VIS = Visual Network; DMN = Default Mode Network; DAN = Dorsal Attention Network; FPN = Frontoparietal Network; VAN = Ventral Attention Network; SMN = Somatomotor Network; LIM = Limbic network. ns = non significant.

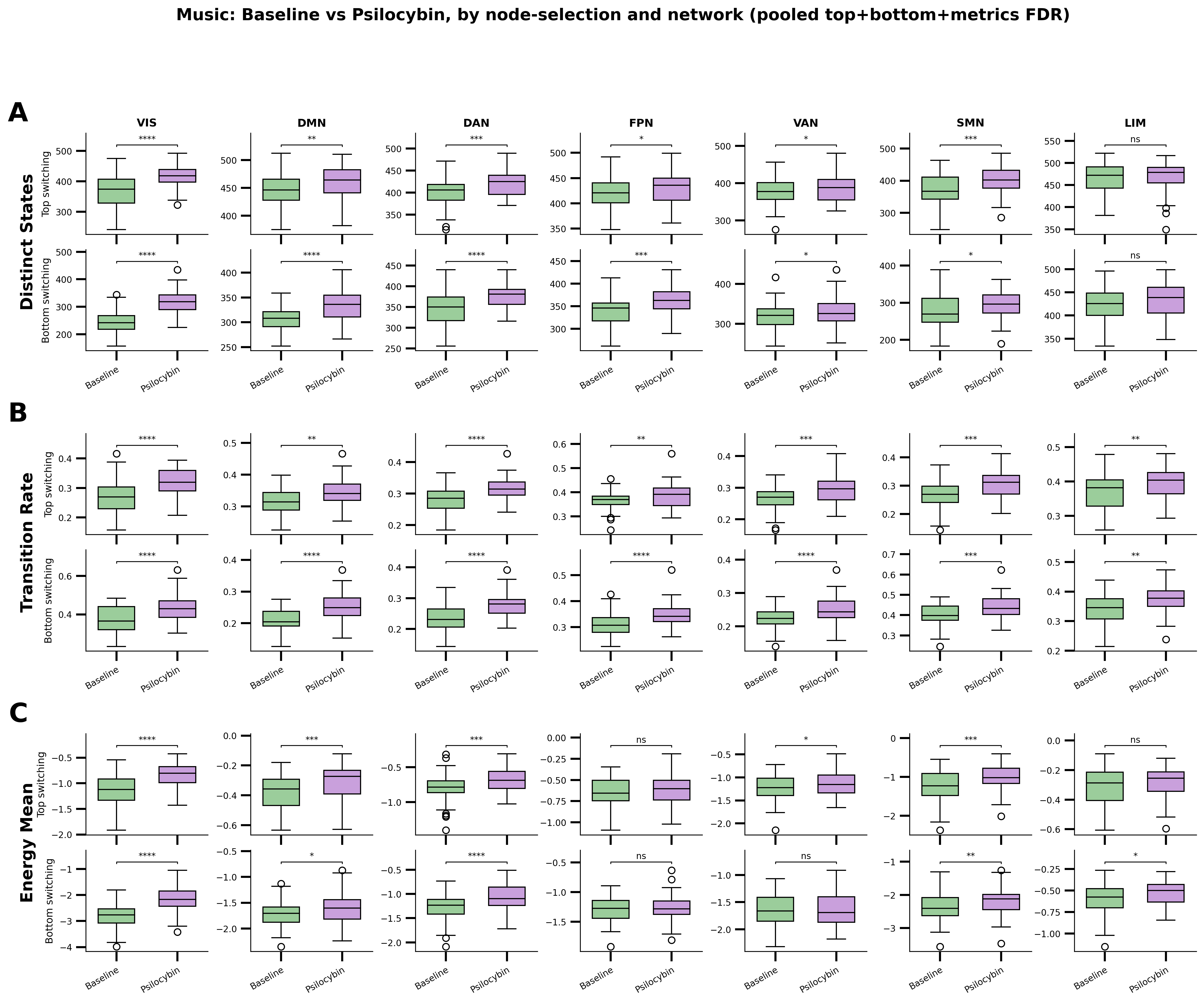
**Figure S7.** Within-networks ELA in the music task. Distribution of the ELA-derived metrics in Baseline and Psilocybin conditions in each network in the Music task. VIS = Visual Network; DMN = Default Mode Network; DAN = Dorsal Attention Network; FPN = Frontoparietal Network; VAN = Ventral Attention Network; SMN = Somatomotor Network; LIM = Limbic network. * = p-FDR < 0.05; ** = p-FDR < 0.01; *** = p-FDR < 0.001; **** = p-FDR < 0.0001; ns = non significant.

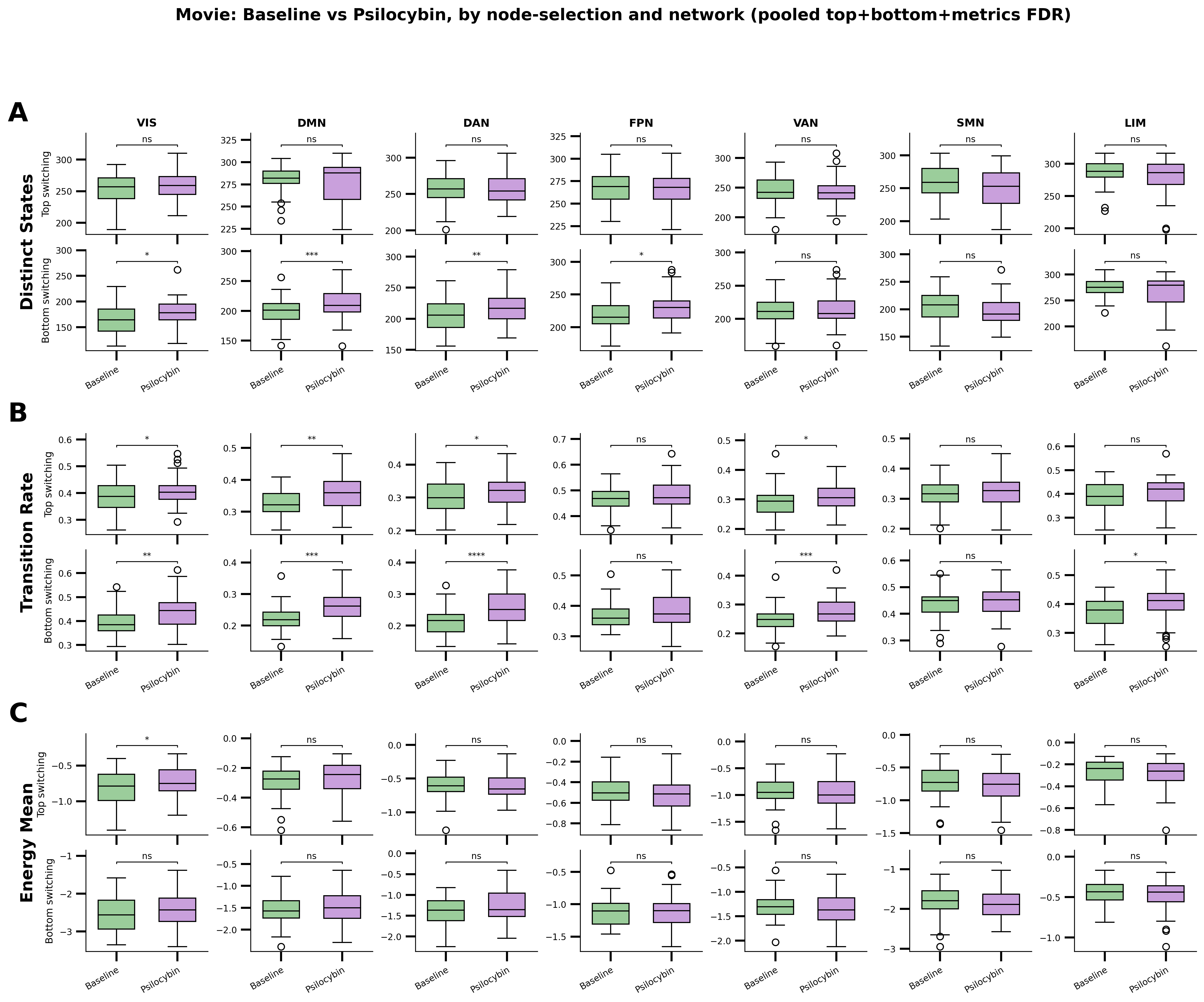
**Figure S8.** Within-networks ELA in the movie task. Distribution of the ELA-derived metrics in Baseline and Psilocybin conditions in each network in the Movie task. VIS = Visual Network; DMN = Default Mode Network; DAN = Dorsal Attention Network; FPN = Frontoparietal Network; VAN = Ventral Attention Network; SMN = Somatomotor Network; LIM = Limbic network. * = p-FDR < 0.05; ** = p-FDR < 0.01; *** = p-FDR < 0.001; **** = p-FDR < 0.0001; ns = non significant.

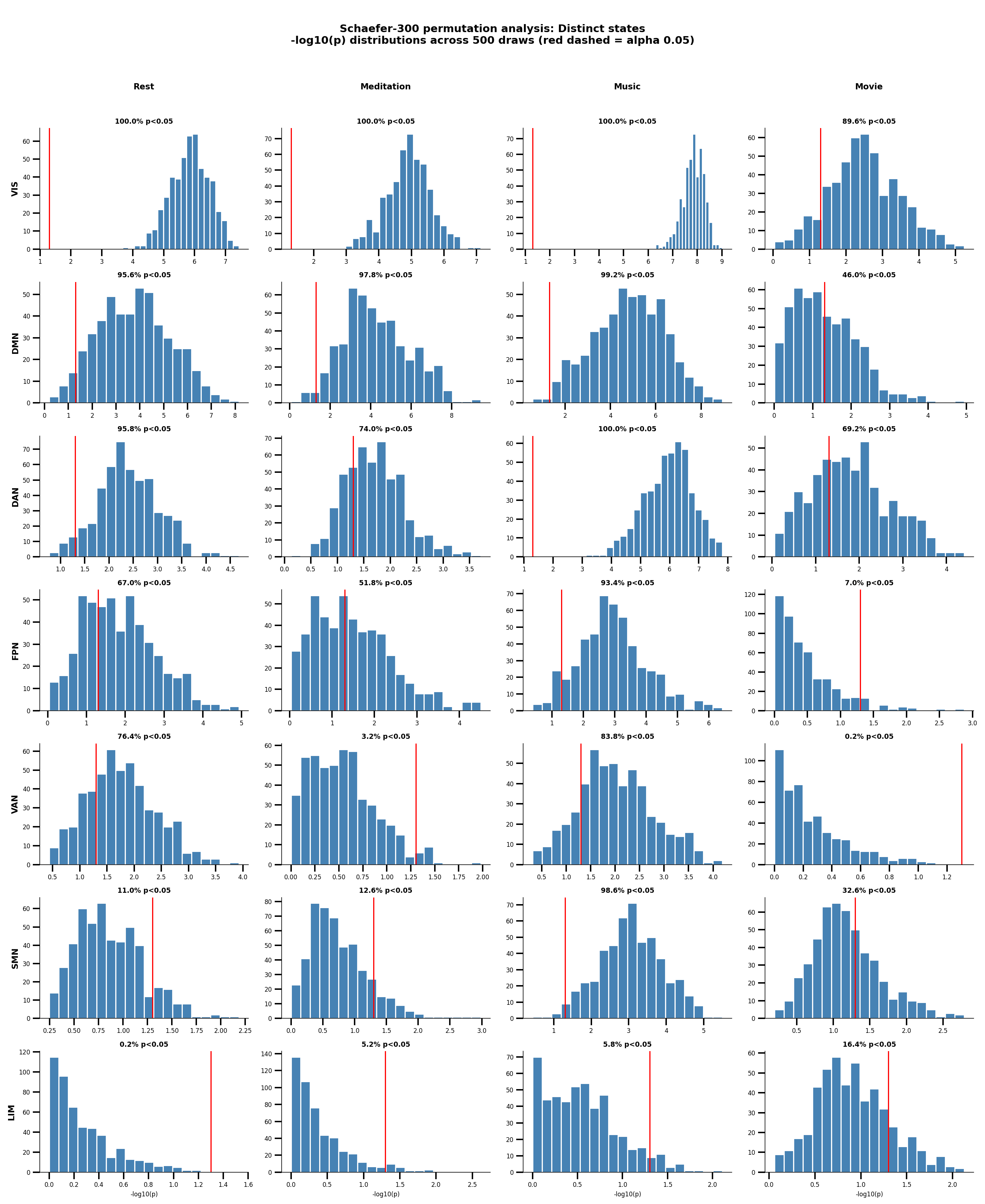
**Figure S9.** Percentage of significant (p < 0.05) baseline-psilocybin comparisons in the number of distinct states, computed over 500 nodes permutations for each task (columns) and network (rows). X-axis = -log(p); y-axis = number of permutations. VIS = Visual Network; DMN = Default Mode Network; DAN = Dorsal Attention Network; FPN = Frontoparietal Network; VAN = Ventral Attention Network; SMN = Somatomotor Network; LIM = Limbic network.

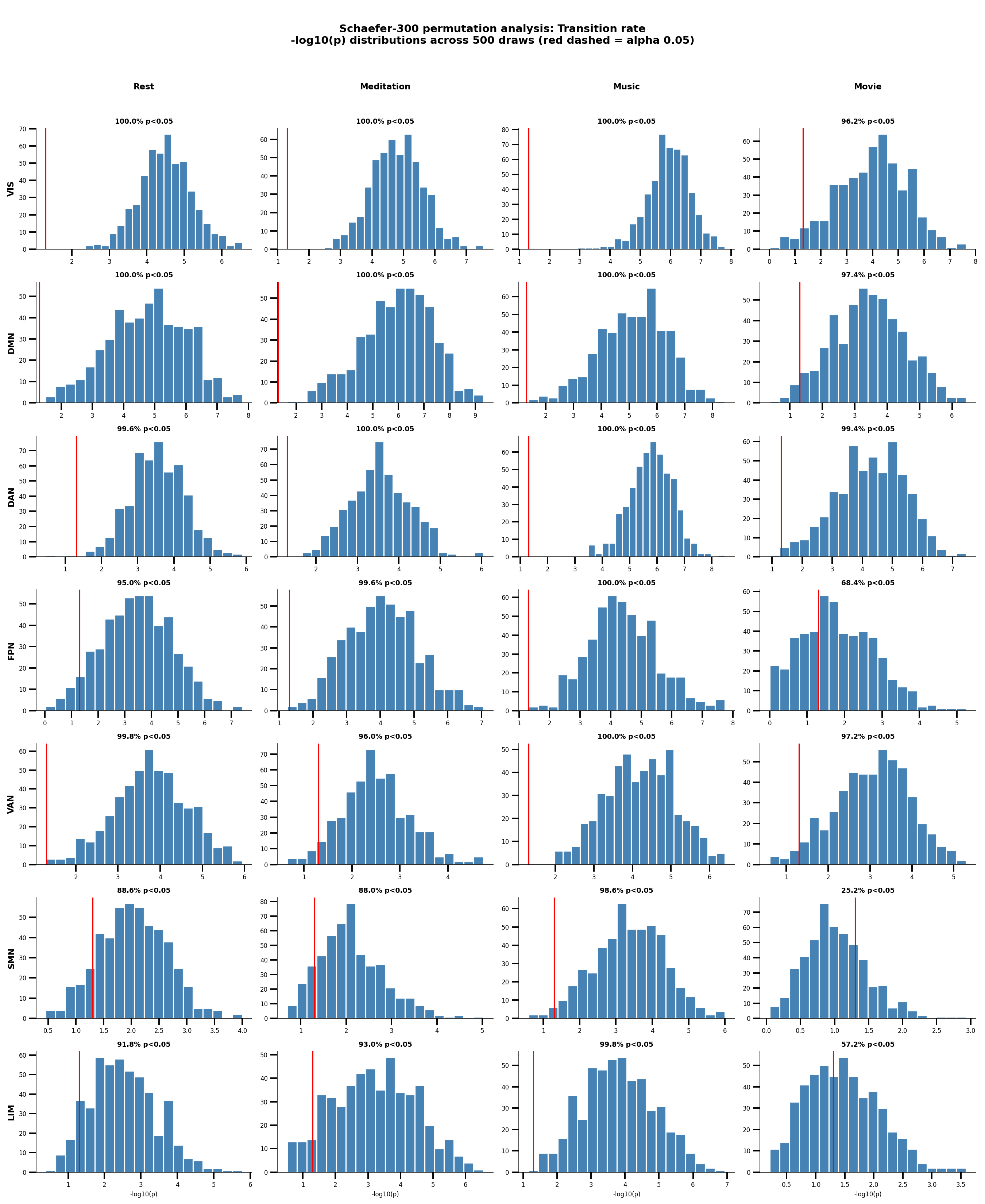
**Figure S10.** Percentage of significant (p < 0.05) baseline-psilocybin comparisons in the transition rate, computed over 500 nodes permutations for each task (columns) and network (rows). X-axis = -log(p); y-axis = number of permutations. VIS = Visual Network; DMN = Default Mode Network; DAN = Dorsal Attention Network; FPN = Frontoparietal Network; VAN = Ventral Attention Network; SMN = Somatomotor Network; LIM = Limbic network.

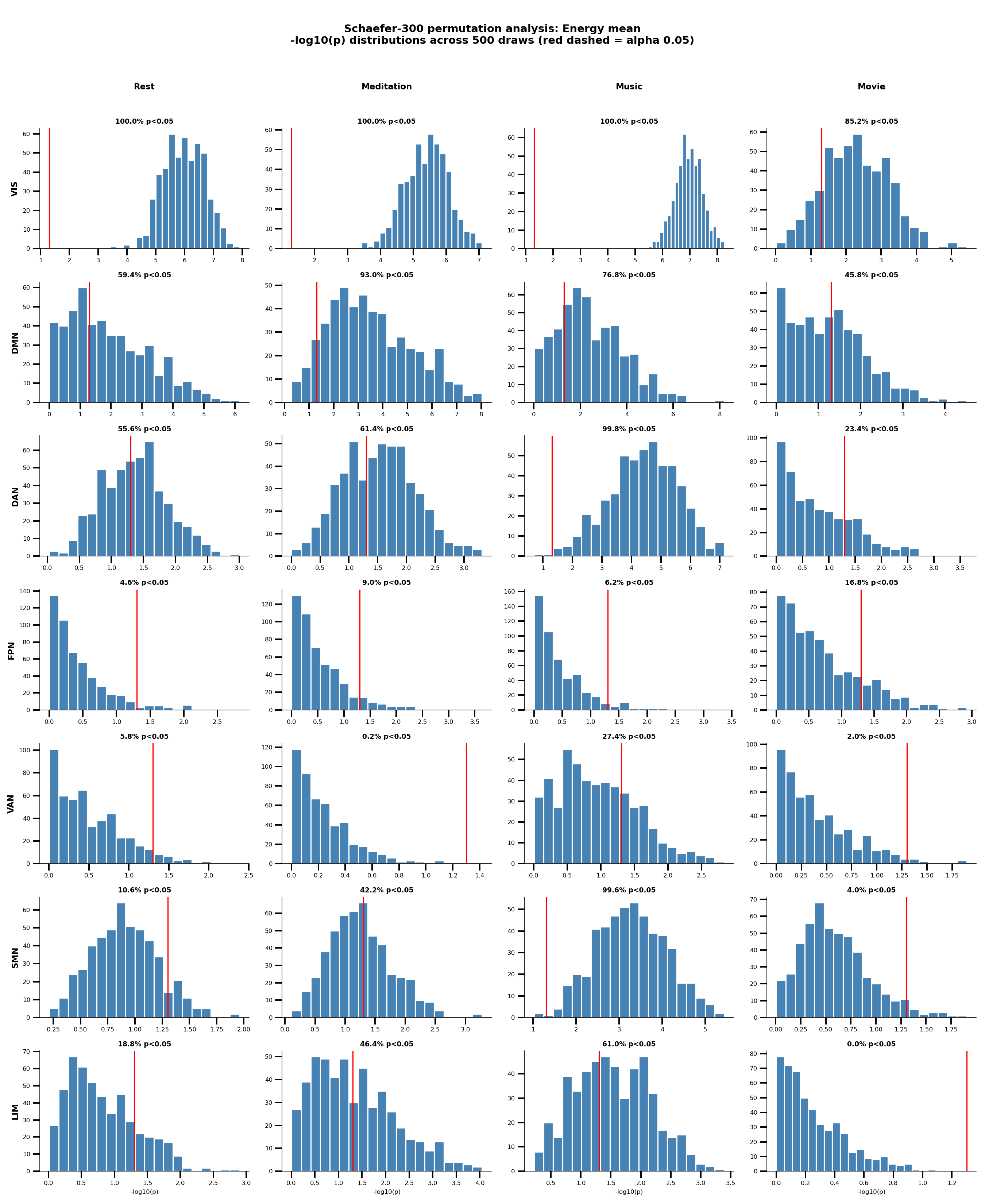
**Figure S11.** Percentage of significant (p < 0.05) baseline-psilocybin comparisons in the mean energy trace, computed over 500 nodes permutations for each task (columns) and network (rows). X-axis = -log(p); y-axis = number of permutations. VIS = Visual Network; DMN = Default Mode Network; DAN = Dorsal Attention Network; FPN = Frontoparietal Network; VAN = Ventral Attention Network; SMN = Somatomotor Network; LIM = Limbic network.

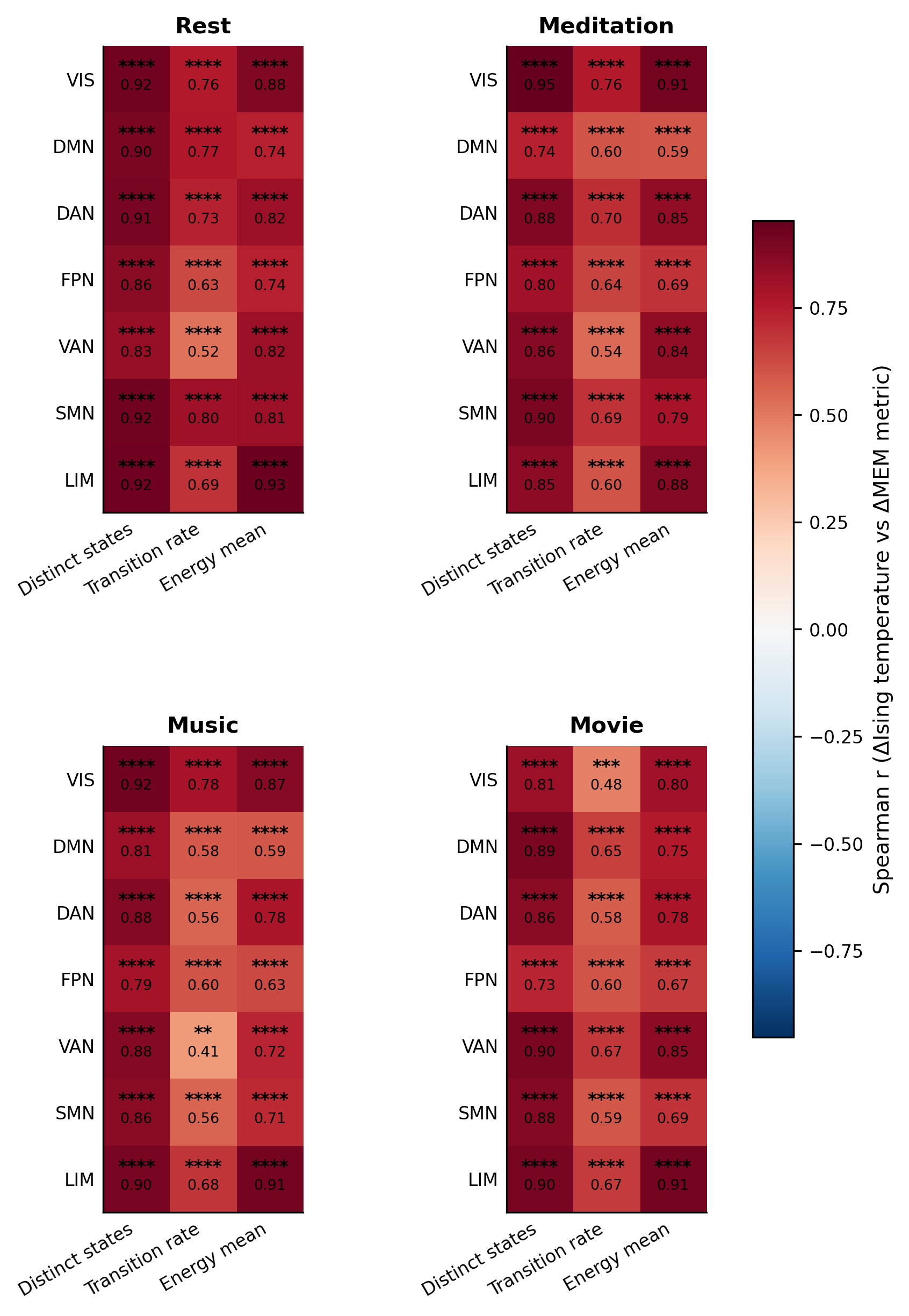
**Figure S12.** For each task and network, Spearman correlation between baseline-psilocybin difference in Ising temperature and ELA metrics.

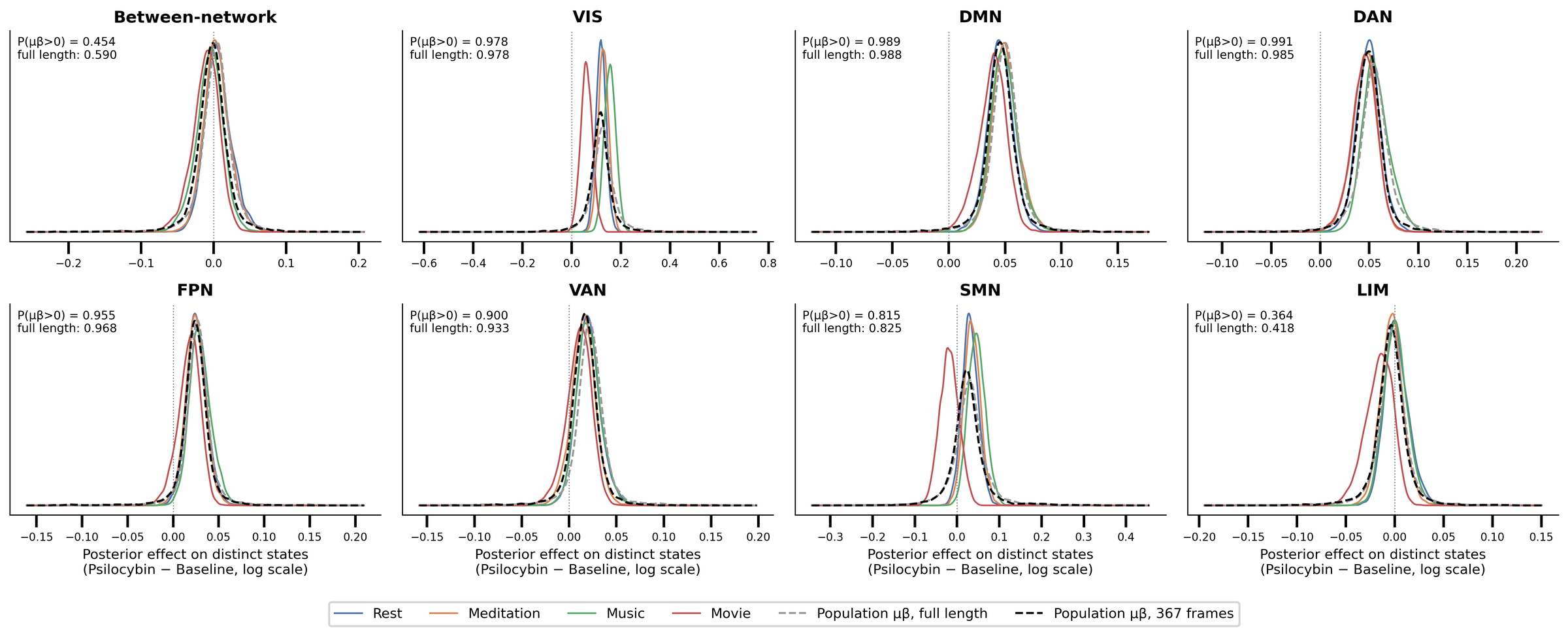

**Figure S13.** Duration-matched Bayesian hierarchical models (367 frames): posterior distributions of the psilocybin effect on the number of distinct states (log scale) for the between-network model and each network. Colored lines, task-specific effects βt; black dashed line, population effect μβ; gray dashed line, population effect of the full-length model. P(μβ > 0) is reported for both. Posterior summaries in Table S4D.

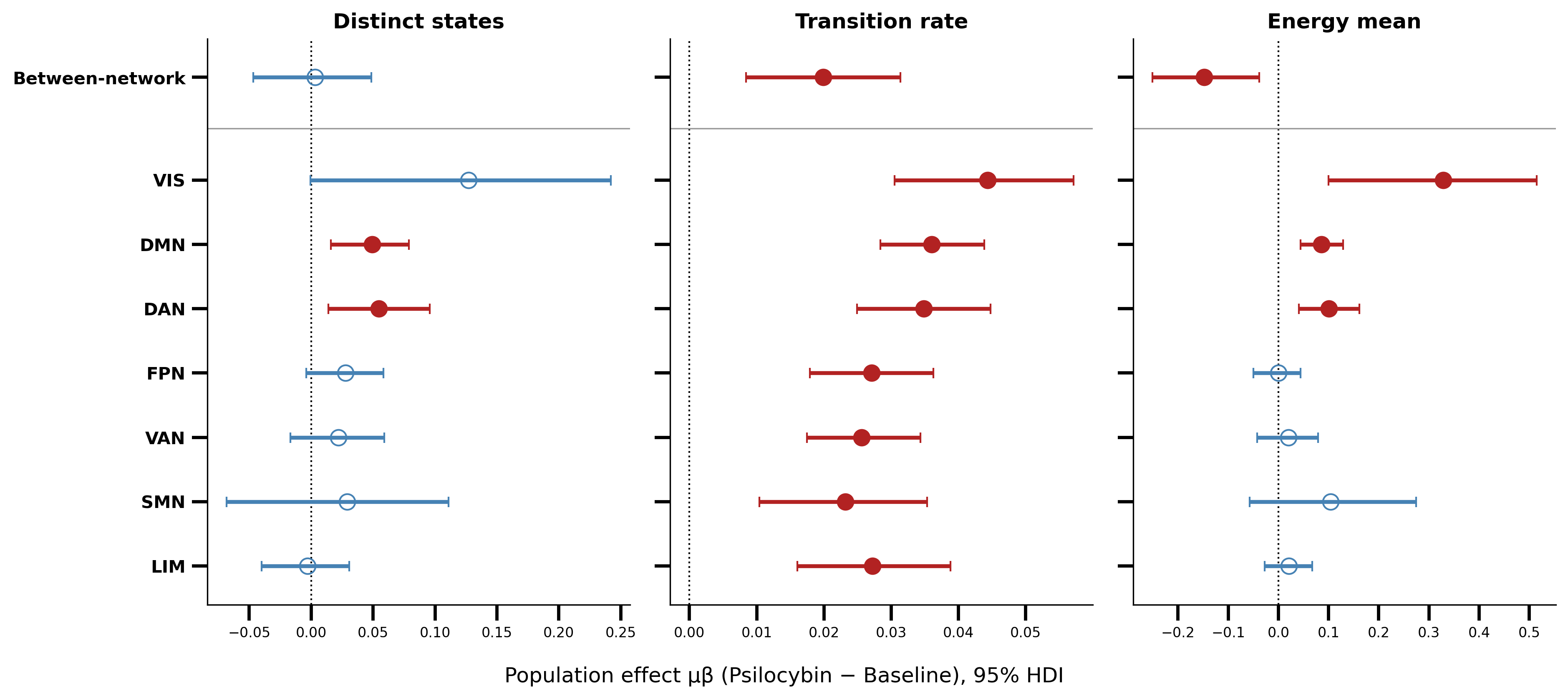
**Figure S14.** 95% Highest Density Interval (HDI) for the population average effects of the ELA metrics in between-networks ELA and within-networks ELA (separately for each network). VIS = Visual Network; DMN = Default Mode Network; DAN = Dorsal Attention Network; FPN = Frontoparietal Network; VAN = Ventral Attention Network; SMN = Somatomotor Network; LIM = Limbic network.

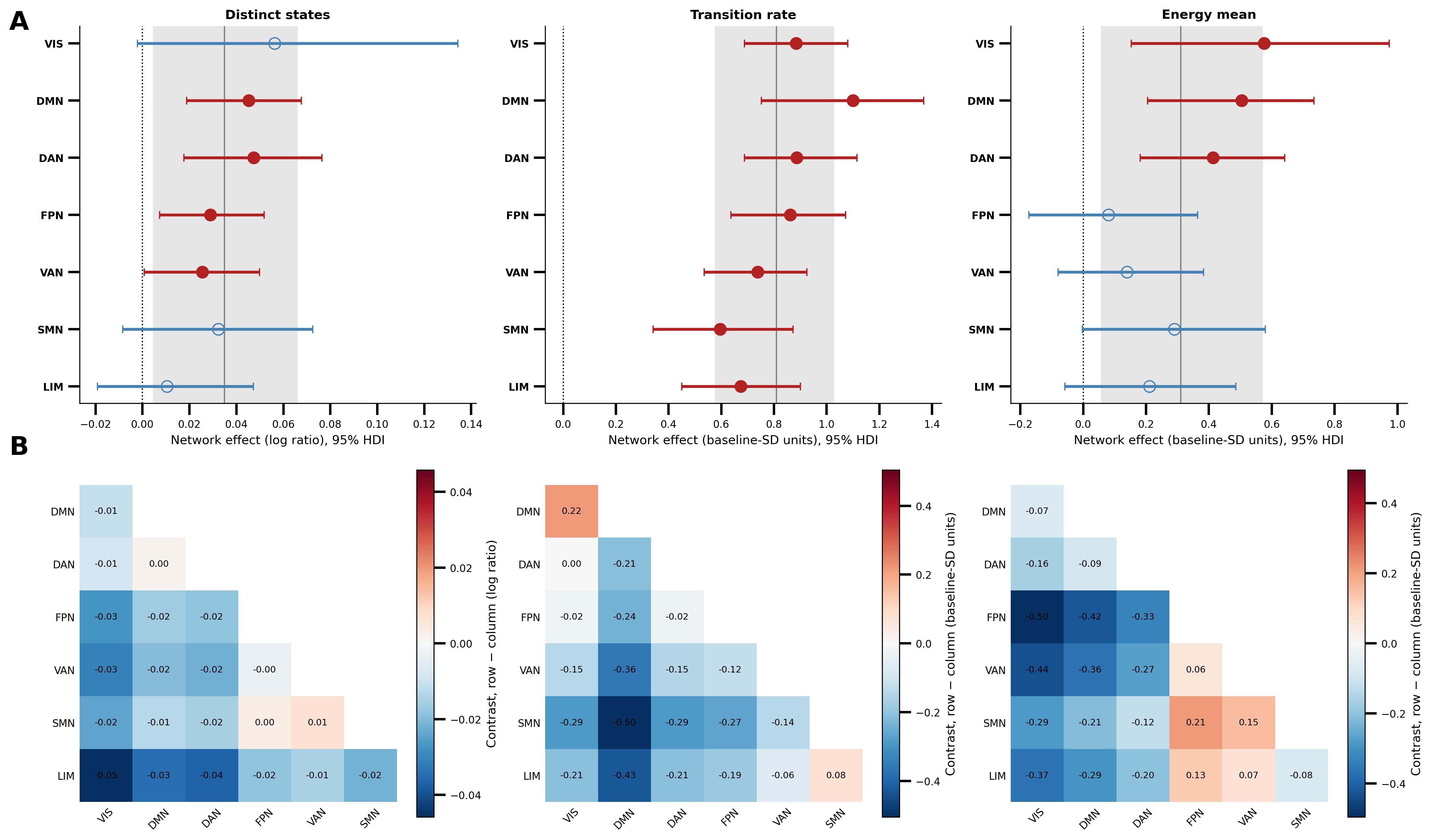
**Figure S15.** Joint hierarchical model across the seven networks. (A) Posterior mean and 95% highest-density interval (HDI) of the psilocybin effect in each network, estimated with network effects partially pooled toward a global effect; distinct states on the log scale (log ratio psilocybin/baseline), transition rate and energy mean in units of each network's pooled within-task baseline SD. Filled red markers: credible effects (95% HDI excludes 0); open blue markers: non-credible effects. Grey line and band: global effect and its 95% HDI; dotted line: 0. (B) Posterior mean of the pairwise differences between network effects (row minus column). No difference was credible (all 95% HDIs include 0; Table S11).

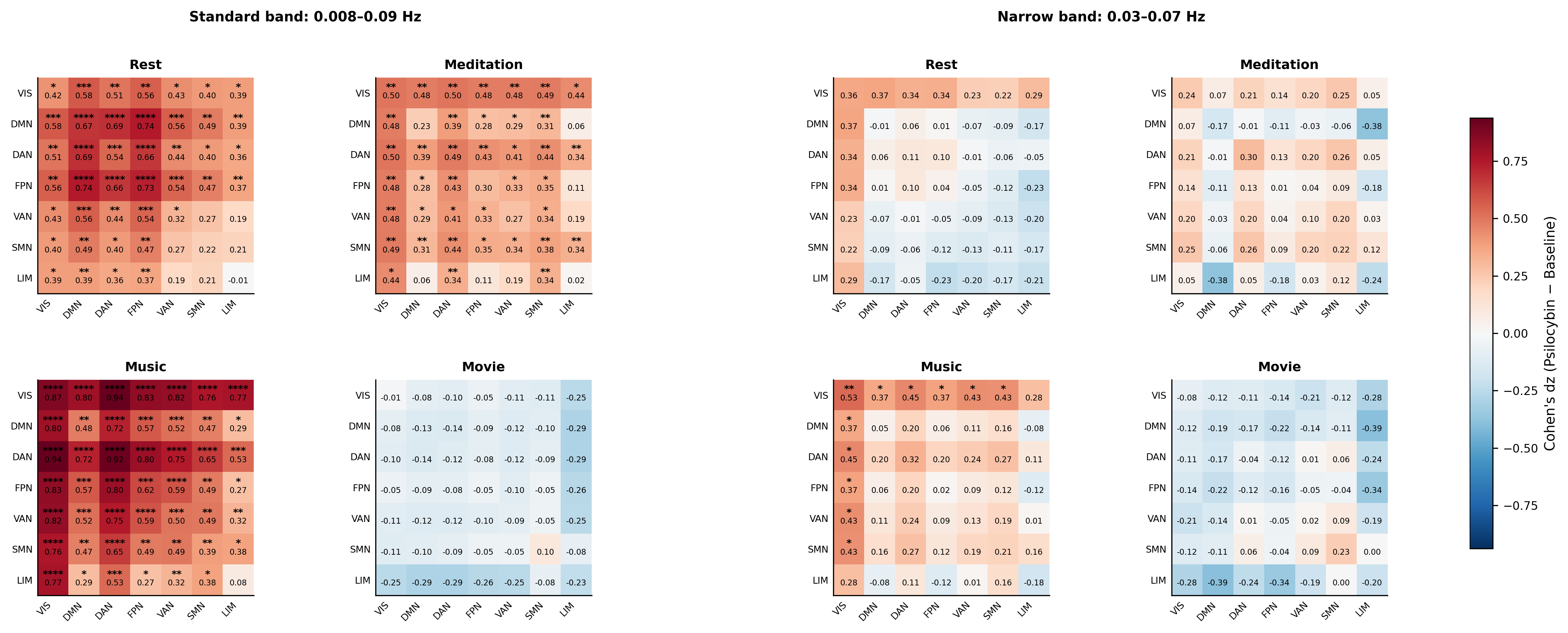
**Figure S16.** For each task and network, differences between baseline and psilocybin conditions in cross-sample entropy (CrEn) using two alternative pipelines, including a standard band-pass filter (left) and a narrower band-pass filter (right). * = p-FDR < 0.05; ** = p-FDR < 0.01; *** = p-FDR < 0.001; **** = p-FDR < 0.0001.

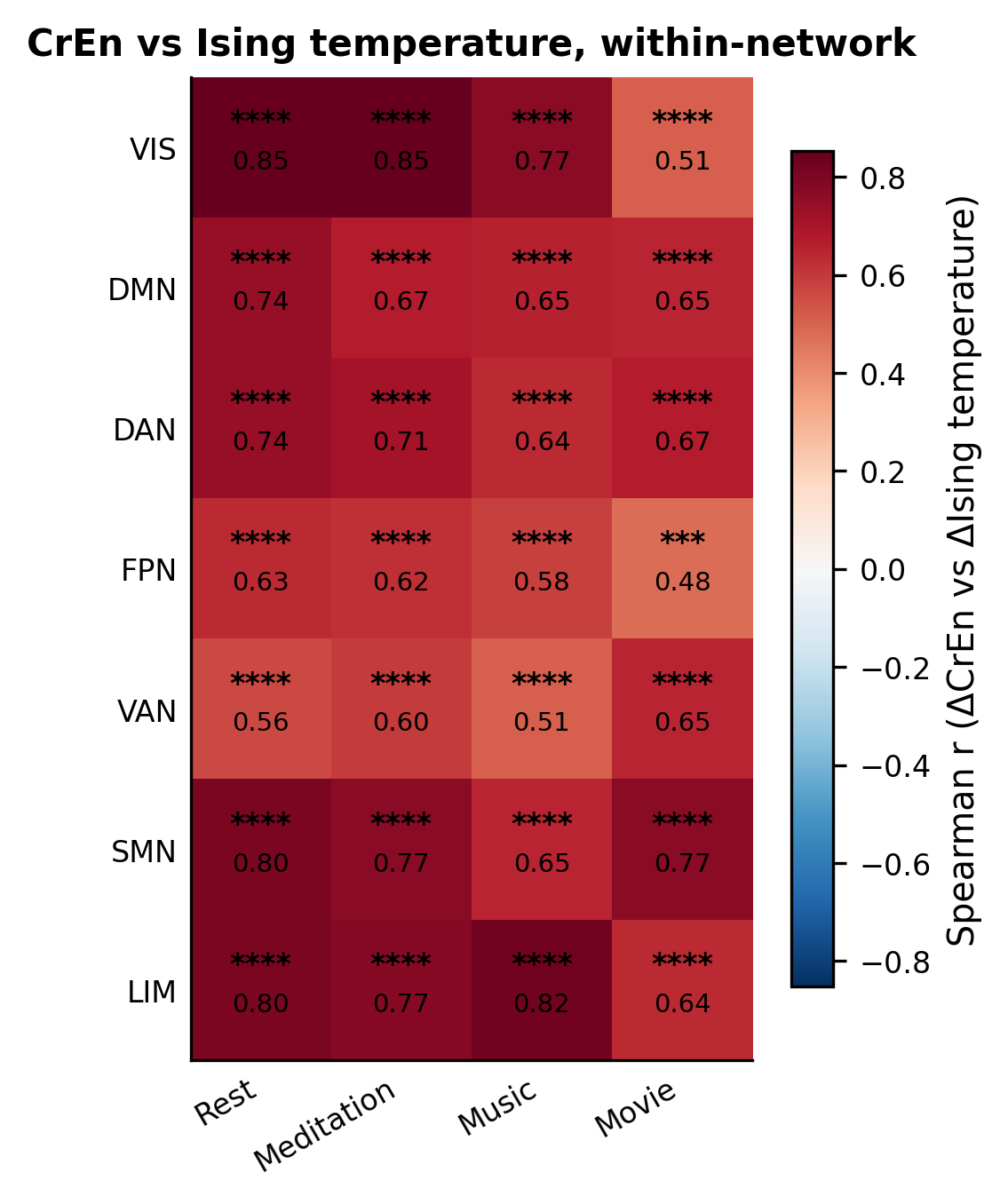
**Figure S17.** For each network and task, Spearman correlations between psilocybin-baseline changes in cross-sample entropy (CrEn) and within-networks Ising temperature. * = p-FDR < 0.05; ** = p-FDR < 0.01; *** = p-FDR < 0.001; **** = p-FDR < 0.0001.

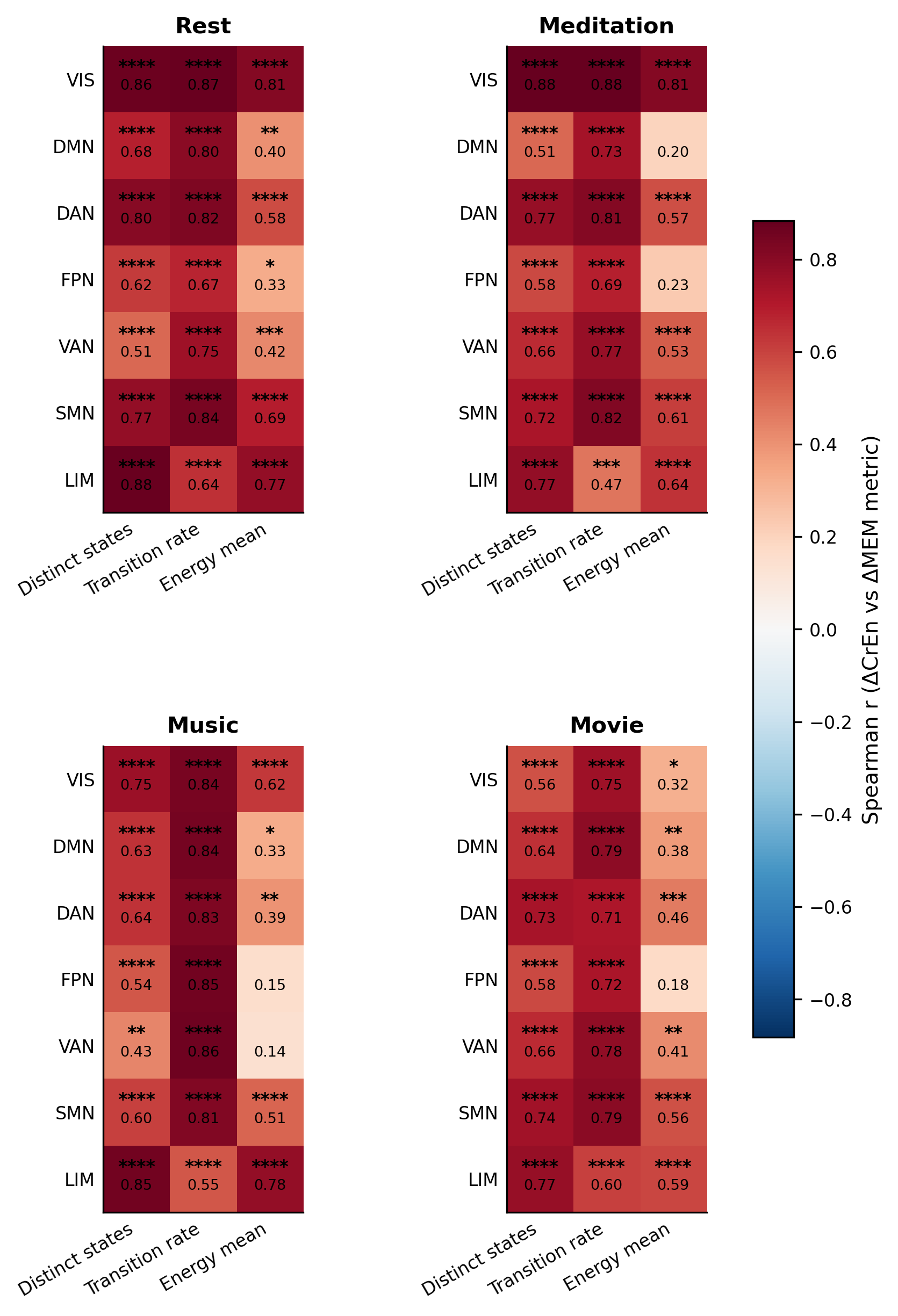
**Figure S18.** For each network and task, Spearman correlations between psilocybin-baseline changes in cross-sample entropy (CrEn) and within-networks ELA metrics. * = p-FDR < 0.05; ** = p-FDR < 0.01; *** = p-FDR < 0.001; **** = p-FDR < 0.0001.

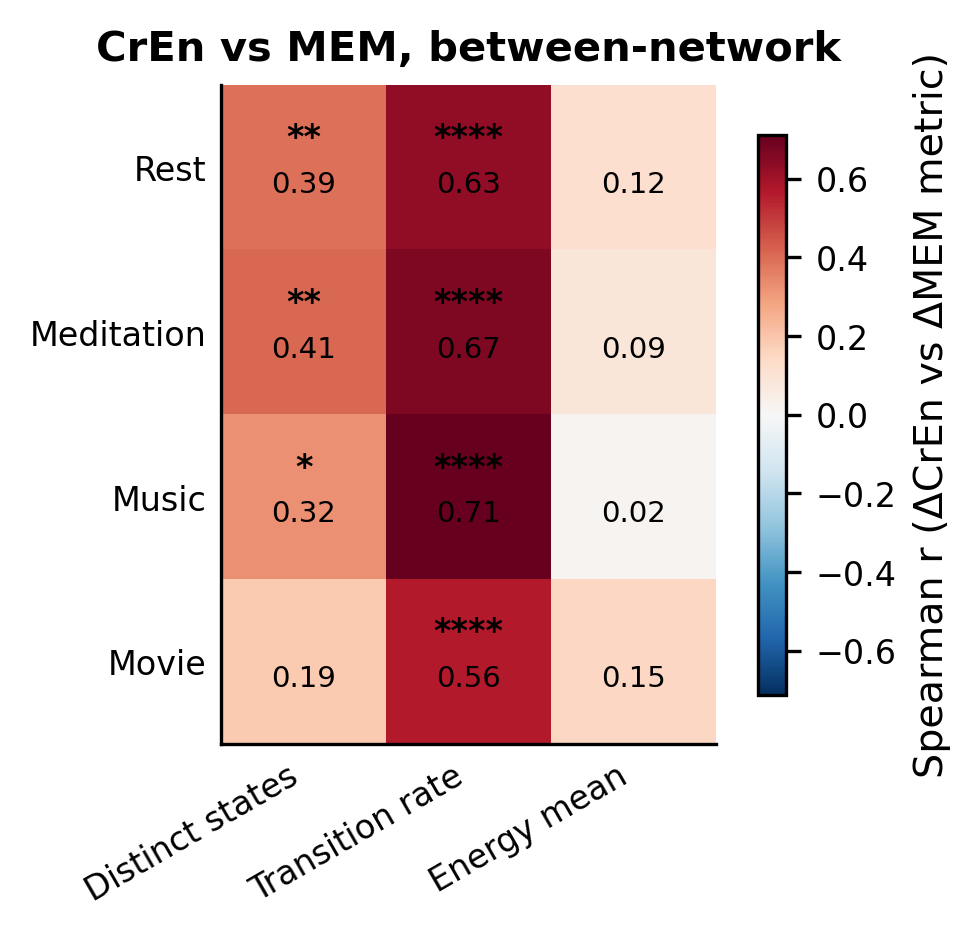
**Figure S19.** For each task, Spearman correlations between psilocybin-baseline changes in whole-brain cross-sample entropy (CrEn) and between-networks ELA metrics. * = p-FDR < 0.05; ** = p-FDR < 0.01; *** = p-FDR < 0.001; **** = p-FDR < 0.0001.

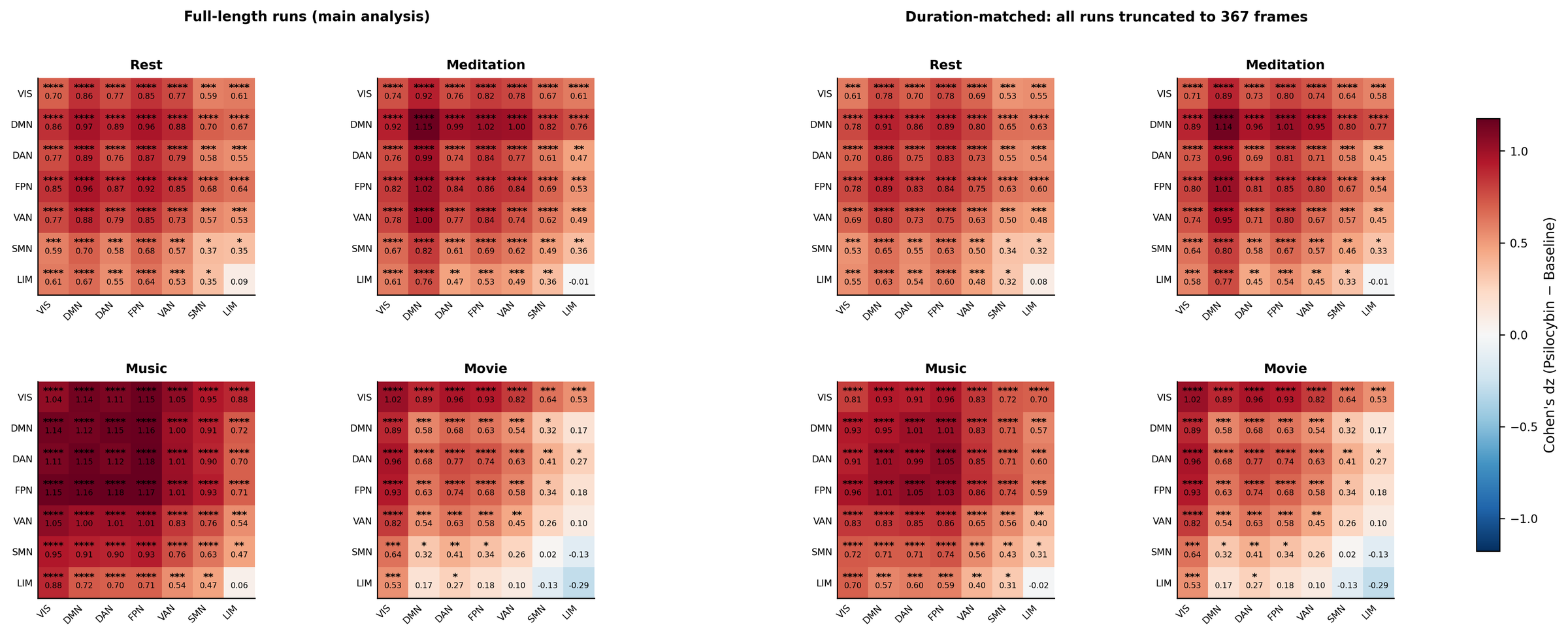

**Figure S20.** For each task and network, differences between baseline and psilocybin conditions in cross-sample entropy (CrEn) with full-length runs (left; main analysis, Figure 5A) and with all runs truncated to 367 frames, the length of the movie run (right). Values are Cohen's dz (psilocybin − baseline), on a color scale shared by the two panels; paired Wilcoxon signed-rank tests, FDR corrected within each task. * = p-FDR < 0.05; ** = p-FDR < 0.01; *** = p-FDR < 0.001; **** = p-FDR < 0.0001.
